# Alpelisib normalizes altered signaling and neuronal network activity in human megalencephaly models

**DOI:** 10.64898/2026.12.16.774613

**Authors:** Faiza Batool, Julianna J. Determan, Gareth Chapman, Komal Kaushik, María Morales Quezada, Jemma C. Gaines, Reuben Saunders, Ramachandran Prakasam, Saumel Ahmadi, Kristen L. Kroll

## Abstract

While previous studies have provided important insights into the clinical presentation of *PIK3CA*-related overgrowth spectrum and megalencephaly associated vascular and brain overgrowth phenotypes, how pathogenic gene variants disrupt human cortical development and neuronal function to contribute to these clinical manifestations in affected individuals remains largely unknown.

Here, we derived new induced pluripotent stem cell models from three patients with somatic mosaic or germline mutations in *AKT3* (p.T288I) and *PIK3CA* (p.E81K; p.E453del) to investigate the consequences for cortical neuron development and function. Isogenic control models were obtained either by isolating clonal, non-mutant lines from mosaic patient fibroblasts or by base-editing correction of the germline variant. These models were specified as dorsal or ventral telencephalic neural progenitors and were also used to derive cortical excitatory neurons. Neuronal and network activity was assessed by high-density multielectrode array recordings, and progenitor and neuronal phenotypes were evaluated following chronic treatment with phosphoinositide 3-kinase inhibitors.

All three mutations caused over-proliferation of neural progenitors with either dorsal or ventral telencephalic identity, while convergently impairing neuronal maturation and causing aberrant neuronal network activity, characterized by increased neuronal bursting and altered network bursting. These alterations were accompanied by disrupted protein homeostasis downstream of constitutive *PI3K/AKT/mTOR* activation, marked by reduced expression of pre- and post-synaptic proteins. Importantly, pharmacological inhibition of this pathway, most consistently with the p110α-selective inhibitor alpelisib, could significantly reverse progenitor hyperproliferation, neuronal network functional alterations and synaptic deficits.

Together, these data demonstrate that hyperactivation of *AKT/mTOR* signaling drives shared neuronal dysfunction across distinct mutations, contributing to *PIK3CA*-related overgrowth spectrum and megalencephaly, while this dysfunction is pharmacologically reversible. Although alpelisib received accelerated US Food and Drug Administration approval in 2022 for patients aged 2 years and older with severe *PIK3CA*-related overgrowth spectrum requiring systemic therapy, its potential to address neurological manifestations of these disorders has not been evaluated. The finding that alpelisib can reverse both cellular and functional phenotypes in neurons carrying overgrowth spectrum- and megalencephaly-associated mutations supports PI3K pathway modulation as a potential strategy for treating the neurodevelopmental manifestations of *PIK3CA*-related overgrowth spectrum and *PI3K/AKT*-related megalencephaly.

## Introduction

Human brain development is a coordinated, tightly regulated process that depends on precise spatial and temporal modulation of intracellular signaling pathways^1,2^. These signaling cascades control fundamental aspects of neurodevelopment, including neural progenitor fate specification, proliferation, migration, and neuronal maturation^3^. These processes occur during embryonic and postnatal development and are essential for establishing and patterning neural structures, while their disruption contributes to the etiology of neurodevelopmental disorders^3,4^. Overgrowth and Intellectual Disability syndromes (OGIDs) are a group of neurodevelopmental disorders typically resulting from mutations either in genes encoding chromatin modifying proteins or those involved in intracellular signaling, with the clinical presentation of affected individuals exhibiting shared features, including brain overgrowth and intellectual disability ^5^.

*PIK3CA*-related overgrowth spectrum (PROS) disorders are a type of OGID, genetically and clinically heterogeneous disorders that arise from either germline or somatic mutation of genes encoding components of the *PI3K/AKT/mTOR* signaling pathway^6,7^. A subset of these OGIDs involve activating somatic mutations in *PIK3CA* or *AKT3,* with patients exhibiting segmental somatic overgrowth, brain malformation, intellectual disability, epilepsy, and/or autism spectrum disorder^8^. The *PI3K/AKT/mTOR* pathway centrally regulates cellular growth, metabolism, proliferation, and survival, and plays essential roles in brain development^9–11^, including regulating neural progenitor expansion, neurite outgrowth, neuronal maturation, synapse formation, synaptic pruning, and vesicular trafficking^12,13^. Consequently, dysregulation of this pathway can profoundly alter neuronal development and circuit assembly, leading to diverse neurological and neuropsychiatric phenotypes^11,13,14^. However, despite well-known contributions of *PI3K*/*AKT3*/*mTOR* mutations to neurodevelopmental disorders^15,16^, it remains unclear how *PIK3CA* and *AKT3* mutations alter brain development to cause PROS and megalencephaly, respectively.

Here, we derived new induced human pluripotent stem cell (iPSC) models from patients with somatic or germline mutation in *PIK3CA* and *AKT3* to study how these mutations alter cortical neuron development and function, establishing an experimental platform for testing potential therapeutic interventions. Upon specification into progenitors and differentiation into neurons, *PIK3CA* and *AKT3* mutations altered the growth and proliferation of dorsal or ventral neural progenitors, while also causing aberrant neuronal network activity. We characterized the molecular mechanisms involved, demonstrating that chronic treatment with the *PI3K* inhibitors alpelisib and A66 reduced neural progenitor proliferation and hyperactive *PI3K/AKT* signaling, while alpelisib treatment also consistently normalized many aspects of the aberrant neuronal network activity in these models. Together, these findings demonstrate consequences of pathogenic hyperactivation of the *AKT/mTOR* signaling underlying the neurodevelopmental etiology of megalencephaly and identified pharmacological inhibitors that can ameliorate multiple disease related phenotypes, including neuronal network dysfunction. Alpelisib is an FDA-approved *PI3Kα* inhibitor used for systemic therapy in patients with severe PROS manifestations^17^; thus our findings support the potential utility of alpelisib and related drugs to also modulate neurological manifestations of OGID disorders. Together, reversal of pathogenesis-related phenotypes across two patient-derived PROS (*PIK3CA* 453del and E81K) and one megalencephaly (*AKT3* T288I) model (hereafter collectively denoted megalencephaly), supports selective pharmacological inhibition of this pathway as a promising strategy for addressing brain overgrowth and megalencephaly-associated neurodevelopmental disorders.

## Materials and methods

### Human PSC model generation and culture

Derivation of new human induced pluripotent stem cell (iPSC) models was approved by the Washington University School of Medicine Institutional Review Board under protocol #201911198 (Principal Investigator: K.L. Kroll) and was conducted in accordance with the Declaration of Helsinki. Written informed consent was obtained from the participants’ parents or legal guardians, including consent for publication of de-identified clinical data and neuroimaging. No human embryonic stem cells were used in this study. Patient-derived iPSCs with *AKT3/PIK3CA* mutations and isogenic control iPSC lines were generated by the Washington University Genome Engineering and Stem Cell Center (GESC). AKT3 T288I iPSCs and isogenic control AKT3 WT-A were generated from a female patient with heterozygous somatic mosaicism for p.T288I (c.863C>T) mutation in the *AKT3* gene. The PIK3CA E81K and isogenic control models (WT-P), were similarly generated from a male patient with heterozygous somatic mosaicism for the p.E81K mutation. The third set of iPSCs was generated from a patient carrying a heterozygous, germline p.453del (c.1359_1361del) mutation in PIK3CA, with the isogenic control model (PDC) generated by correcting the mutation using CRISPR/Cas9 base editing. Identities of all lines were validated by STR profiling. Cell lines generated in this study were banked at the WiCell Research Institute and are available upon request through WiCell under accession numbers AKT3-T288I (WUSTLi002-A), WT-A (WUSTLi002-B), PIK3CA-E453del (WUSTLi003-A), WT-B (described as PDC in this manuscript) (WUSTLi003-B), PIK3CA-E81K (WUSTLi004-A), and WT-P (WUSTLi004-B).

All iPSCs were maintained under feeder-free conditions on vitronectin (Gibco™) coated plasticware in StemFlex Medium (Gibco™) at 37°C with 5% CO2. Experiments were carried out between passages 10-50 for all iPSCs lines, and mycoplasma testing was regularly performed (MycoAlert mycoplasma detection kit [Lonza, LT07-118]). All lines were regularly ensured to be free of bacterial and fungal contamination during experimental work, maintenance and stock derivation. Cytogenetic analysis was performed by GTW banding, counting 20 metaphase cells, and ensuring that all 20/20 cells for each clonal line (AKT3 T288I, AKT3 WT-A, PIK3CA E81K, PIK3CA WT-P, PIK3CA 453del and PDC) had a normal karyotype. Induced glutamatergic-like neurons (iGluts) were produced by transducing cell lines with lentivirus carrying pLVX-UbC-rtTA-Ngn2:2A:EGFP. Complete details for lentivirus production and stable line generation are in the Supplementary Material.

### Dorsal telencephalic progenitor specification and cortical excitatory neuron differentiation

Specification of iPSCs as dorsal telencephalic progenitors (D-NPCs) and differentiation into cortical glutamatergic neurons (cEX) was carried out as previously described^18^. Briefly, embryoid bodies (EBs) were generated from iPSCs and maintained in EB formation media supplemented with 10 µM Y-27632 from day (D) −3 to 0. D-NPC specification was initiated by the replacement of EB formation media with N2B27 supplemented with 10 µM SB, 100 nM LDN, 10 µM Y-27632 and 2 µM XAV. N2B27 (without vitamin A) was comprised of 2/3 DMEM/F12, 1/3 Neurobasal™ Medium (Gibco™), N2 supplement (Gibco™), B-27 supplement (without Vitamin A), Glutamax, β-mercaptoethanol, non-essential amino acids and penicillin-streptomycin solution. EBs were maintained on an orbital shaker at 80 rpm and fed every other day by half media replacement from D0-D10 of differentiation. For D-NPC specification, media was replaced with N2B27 supplemented with SB, LDN and XAV, and from D6-D10 with N2B27 supplemented with SB and LDN. On D10 of differentiation, EBs were plated onto Matrigel (Corning) and laminin coated plasticware. Adherent EBs were fed with N2B27 every other day by half media replacement until D20 of differentiation, at which point cells were considered D-NPCs. Cells were collected on D20 as D-NPCs using Accutase for immunoblotting, immunocytochemistry (ICC) and qRT-PCR experiments.

To differentiate D-NPCs into cEXs, D-NPCs were dissociated using Accutase and plated onto Matrigel and laminin coated plasticware in N2B27, with a composition of 2/3 DMEM/F12, 1/3 Neurobasal™ medium, N2 supplement, B-27 supplement (with vitamin A) (Gibco™), Glutamax, β-mercaptoethanol, and penicillin-streptomycin solution. D-NPCs were fed with half media changes, using N2B27 supplemented with CultureOne™ supplement (Gibco™) from D22-D24 and 5 µM DAPT (Selleckchem) and 1 µM PD0332991 (PD, Selleckchem) from D26-D28. Cells were then maintained in N2B27 supplemented with 20 ng/mL BDNF (R&D Systems), 200 µM ascorbic acid (Sigma-Aldrich) and 0.5 µM Cytarabine (R&D Systems) until D40-D50 of differentiation with 1/2 media replacements performed every 2 days. Cells were collected as cEXs after 50 days of differentiation for qPCR analysis.

### Ventral telencephalic progenitor specification of iPSCs

iPSCs specification into MGE like progenitors with a ventral telencephalic progenitor (V-NPC) fate was conducted after our prior studies^19,20^. Briefly, EBs were produced and maintained for 3 days (D-3 to D0) before specification was initiated by switching to ventral specification media (VSM), constituting D0 of differentiation. VSM was comprised of Neurobasal-A, B-27 supplement, Glutamax, β-Mercaptoethanol, Non-Essential Amino Acids, Penicillin-Streptomycin Solution (all from Gibco™) supplemented with 10 µM SB-431542 (SB, Selleckchem), 100 nM LDN-193189 (LDN, Tocris Biosciences), 100 nM Smoothened Agonist (SAG, Selleckchem), and 2 µM XAV-939 (XAV, Selleckchem). VSM was supplemented with 10 µM Y-27632 from D0 to D2.

On D10 of differentiation, EBs were plated onto Matrigel and laminin (Sigma-Aldrich) coated plasticware. Cells were fed by half media replacement with VSM on D12 and D14. On D15, cells were specified as V-NPCs^21^. V-NPCs were replated using Accutase and were cultured for 2 days in VSM before collection for ICC. For differentiation, neurospheres were formed from MGE-like progenitors using AggreWell™800 Microwell Culture Plates in ventral telencephalic neuroectoderm differentiation media (VDM) supplemented with 10 μM Y-27632. VDM contained Neurobasal-A (Life Technologies), B-27 supplement (without Vitamin A; Life Technologies), Glutamax (Life Technologies), β-Mercaptoethanol (Life Technologies), Non-Essential Amino Acids (Life Technologies) and Penicillin-Streptomycin Solution (Life Technologies). Neurospheres were maintained for 2 days in AggreWell™800 Microwell Culture Plates and then on an orbital shaker for 2 days at 80 rpm. After 19 days of differentiation from iPSCs, neurospheres were plated onto Matrigel- and laminin- (5 μg/mL) coated plates and maintained in VDM supplemented with BDNF (20 ng/mL; PeproTech), with additional medium added 24 hours after plating.

### Direct iPSC reprogramming to derive cortical glutamatergic-like neurons (iGluts)

Induced glutamatergic-like neurons (iGluts) were generated by doxycycline-inducible overexpression of Neurogenin-2 (NGN2), as previously described^19,22^. iPSC lines carrying the inducible NGN2 construct were maintained under selection with 0.5 µg/mL puromycin. Two days before induction (D −2), cells were dissociated with Accutase and seeded onto Matrigel-coated cultureware in StemFlex medium containing Y-27632 and puromycin, then allowed to recover for 48 h. NGN2 expression was induced on D0 by adding 4 µg/mL doxycycline (Sigma-Aldrich). Cultures were fed daily with StemFlex medium from D0-D2 and with iGlut medium (N2B27, as described above) from D2-D6, with doxycycline, Y-27632 and puromycin present throughout this period.On D6, iGluts were seeded onto poly-ornithine and polyethylenimine coated high-density multielectrode array (HD-MEA) plates and treated with 1 µM AraC from D6-D8 to remove proliferating cells. Cultures were then fed every two days with iGlut medium supplemented with 10 ng/mL BDNF. On D15, cultures were switched to maturation medium (MM) comprised of BrainPhys™ Neuronal Medium (Stem Cell Technologies) supplemented with B27 plus supplement (Gibco), penicillin, streptomycin, 10 ng/mL BDNF and maintained until D45. Neuronal activity was recorded on D35, D40 and D45.

### Cellular Phenotyping

Quantification of neurospheres was performed in D-NPCs or V-NPCs after 12 days of differentiation. A minimum of 20 neurospheres per biological replicate were imaged to measure sphere size and outgrowth. Images were analyzed using ImageJ and relative outgrowth was defined as the area of cell outgrowth from the plated neurospheres, normalized to the corresponding sphere size. Changes in proliferation and lineage marker expression were assessed by RT-qPCR and immunocytochemistry 4 days after D-NPCs or V-NPCs specification was complete. Changes in PI3K/AKT/mTOR signaling and proliferation were assessed by immunoblotting using D-NPC or V-NPC samples with or without chronic drug treatment. For further information on the methods described above, see Supplementary Material.

### Drug screening and treatment

D-NPC or V-NPC neurospheres were chronically treated with either an individual compound from the drug panel (**Supplementary Table S1**) or with vehicle only control (DMSO). Drug exposure was initiated from D6 of differentiation and continued to D15 for V-NPCs and D20 for D-NPCs. Images for outgrowth were taken at D12 of differentiation, using a 4x objective, quantifying >20 neurospheres per biological replicate across a minimum of 3 biological replicates per condition. Sphere size and outgrowth were measured using ImageJ and outgrowth defined as described above. Throughout the treatment period, cultures received half-media changes with N2B27 (for D-NPCs) or VSM (for V-NPCs), supplemented with either high or low drug doses according to the experimental design. Cells were fixed using 4% PFA or collected for RNA and protein isolation for downstream analysis.

Selection of the potent *PI3K* inhibitors A66 and alpelisib during the drug-screening phase was based on altered Ki67 mRNA expression levels, as measured in D-NPCs at D20 of differentiation. Changes in *PI3K/AKT/mTOR* signaling and effects on proliferation were subsequently assessed by immunoblotting of D-NPCs or V-NPCs, with versus without chronic drug exposure. Additional methodological details are provided in the Supplementary Material.

### High Density MEA (HD-MEA)

For functional analyses of iGlut neuronal networks, we used the high-density HyperCAM Alpha system (3Brain) and accompanying BrainWave5 software, with primary data analysis performed using BrainWave5 software. Ten-minute full-frame raw electrophysiological recordings were acquired on days 35, 40, and 45 (D35, D40, and D45) using BrainWave5 software. For chronic drug treatment, alpelisib (2.5 μM), A66 (2 μM), and rapamycin (10 nM) were diluted in 2 mL of maturation medium (MM) and added to MEA cultures at each half-media change. Vehicle-control cultures were treated with DMSO in parallel. Electrodes with a mean firing rate (MFR) above 0.1 Hz were considered active, and MFR, bursting frequency, inter-burst interval (IBI) and inter-spike interval (ISI) within bursts were averaged across active electrodes for each MEA. MEAs with fewer than 2% active electrodes were excluded from analysis. Network burst (NB) frequency was calculated for each MEA, while inter-network burst interval (INBI), network burst duration and spikes per network burst were obtained from individual network-burst events pooled across the three MEAs per condition. Additional details on electrophysiology and MEA analyses are provided in the Supplementary Materials.

### Quantification and Statistical analysis

Where appropriate, statistical analysis was carried out using GraphPad Prism version 11 (GraphPad Software; La Jolla, CA, USA, available from www.graphpad.com). Unless otherwise stated, technical replicates were averaged before statistical analysis. Neurosphere outgrowth was analyzed on individual neurospheres by two-tailed Mann-Whitney test (mutant versus isogenic control) or by Kruskal-Wallis test with Dunn’s multiple comparisons test (drug treatment). HD-MEA measures obtained per MEA were analyzed by two-tailed Welch’s t-test (mutant versus isogenic controls at D45) or by repeated-measures two-way ANOVA (genotype/treatment condition × time point) with Šídák’s multiple comparisons test (D35-45). MFR and burst frequency were averaged across active electrodes (MFR > 0.1 Hz) for each MEA. For drug treatment experiments, MFR, burst frequency and NB frequency were analyzed per MEA by ordinary one-way ANOVA with Šídák’s multiple comparisons test (isogenic control versus mutant, mutant versus DMSO-treated mutant, and each compound versus DMSO) for all three models. INBI, network burst duration and spikes per network burst were analyzed at the level of individual network-burst events pooled across the three MEAs per condition, using the same tests. For HD-MEA experiments, each MEA was derived from an independent differentiation (n = 3 MEAs per condition, except 453del + A66, n = 2, where one MEA with < 2% active electrodes was excluded). Baseline recordings of T288I and 453del iGluts and their isogenic controls were acquired on 1,024-electrode chips, whereas baseline recordings of E81K iGluts and WT-P controls and all drug treatment experiments were acquired on 2,304-electrode chips; therefore, each mutant line was compared only with its own isogenic control recorded on the same chip type. A minimum of 3 independent differentiations (n=3) were used for each time point or biological condition, with the number of independent differentiations (biological replicates) used for each sample listed in figure legends as n. Results in figures are presented as group mean +/− standard error (SE), indicating each biological replicate used for the analysis unless otherwise specified in figure legends. Statistical significance is indicated as follows: ns = not significant; ∗, p < 0.05; ∗∗, p < 0.01; ∗∗∗, p < 0.001; ∗∗∗∗, p < 0.0001, unless otherwise specified in figure legends. Supplementary source data underlying the immunoblot, immunocytochemistry and puncta quantifications are provided in Supplementary source data 1, and data for the HD-MEA measures are provided in Supplementary source Data 2.

## Results

### Clinical spectrum of *PI3K/AKT* pathway variants and generation of patient-derived iPSC models

We characterized three individuals with variants in genes encoding *PI3K/AKT* pathway proteins, *AKT3* p.T288I (Patient 1), *PIK3CA* p.Glu453del (Patient 2), and *PIK3CA* p.E81K (Patient 3), with clinically overlapping phenotypes^23,24^ of megalencephaly and global developmental delay, consistent with the genotype–phenotype relationship described for mutations in this pathway. Typically, more widely distributed variants produce diffuse brain overgrowth with cognitive impairment, whereas low-level somatic mosaicism for these variants results in focal malformations such as hemimegalencephaly^25,26^. While all three patients have white matter and structural abnormalities, Patient 1 exhibited hemimegalencephaly, Patient 2 exhibited bilateral sylvian polymicrogyria, and Patient 3 exhibited both hemimegalencephaly and bilateral sylvian polymicrogyria (**Fig. 1a-c**; **Table 1**). Furthermore, electroencephalogram (EEG) recording revealed an absent posterior dominant rhythm in all patients, with generalized slowing in Patient 2 and asymmetric slowing lateralized to the side of greater hemispheric overgrowth in Patients 1 and 3. Interictal epileptiform abnormalities were multifocal in Patient 2 and focal in Patient 3 (**Fig. 1a-c**). In accordance with drug-resistant epilepsy criteria characteristic of *PI3K/AKT3* pathway variants^14,27^, both Patients 1 and 2 developed refractory epilepsy including focal motor, tonic, staring, and generalized tonic–clonic seizures beginning at 13 and 5 years of age and require multiple antiseizure medications. To date, Patient 3 only has provoked seizures and has not developed epilepsy through 5 years of age. Systemic features segregated with the clinical diagnosis and included capillary malformations, cardiac abnormalities, obstructive sleep apnea, scoliosis, and hemihypertrophy. Together, these cases illustrate that *PI3K/AKT* pathway hyperactivation may produce related clinical phenotypes, while the degree of epilepsy severity varies (**Table 1**). The PIK3CA p.E453del and p.E81K variants are recurrent, have been reported in multiple affected individuals, and are classified as pathogenic^24,28^. By contrast, AKT3 p.T288I is a single-submission variant that is absent from population databases but has not previously been reported in an affected individual; it is therefore currently classified in ClinVar as a variant of uncertain significance (**Supplementary Table S2**). We therefore used these models to ask directly whether p.T288I alters PI3K/AKT/mTOR signaling and cortical development.

**Table I.** Clinical features of individuals with PIK3CA related overgrowth spectrum and megalencephaly under study.

|  | ***Gene*** |  |  |
|  | ***AKT3 (Patient 1)*** | ***PIK3CA (Patient 2)*** | ***PIK3CA (Patient 3)*** |
|---|---|---|---|
| ***Mutation*** | p.T288I | p.E453del | p.E81K |
| ***Mutation status*** | Mosaic | Heterozygous mutation in blood; CRISPR corrected to derive pair | Mosaic |
| ***cDNA*** | NM_005465.7(AKT3):c.863C>T p.(Thr288Ile) | NM_006218.4(PIK3CA)c.1359_1361del p.(Glu453del) | NM_006218.4(PIK3CA):c.241G>A p.(Glu81Lys) |
| ***Genomic location*** | 1: 243563805 (GRCh38) | 3: 179210290-179210292 (GRCh38) | 3: 179199066 (GRCh38) |
| ***Sex*** | Female | Male | Male |
| ***Mutation in literature*** | Not reported previously; in kinase domain | Prior cases only MCAP (in C2 domain of protein) | MCAP only associated mutation (in N-terminal p85 binding domain) |
| ***Clinical*** |  |  |  |
| ***Diagnosis*** | MPPH<sup>a</sup>-VUS-Megalencephaly-polymicrogyria-polydactyly-hydrocephalus syndrome | MCAP<sup>b</sup>; PIK3CA related overgrowth syndrome | MPPH-megalencephaly polymicrogyria polydactyly hydrocephalus syndrome. |
| **Intellectual/Learning disability** | severe intellectual disability | profound intellectual disability | n/a |
| **Megalencephaly** | yes | yes | yes |
| **Speech delays** | yes | yes | yes |
| **Autism** | yes | yes | no |
| ***Seizure characteristics*** |  |  |  |
| ***Provoked seizures*** | yes | yes | yes |
| ***Epilepsy*** | yes | yes | no |
| ***Refractory epilepsy*** | yes | yes | no |
| ***Seizure onset age*** | 13 years | 5 years | n/a |
| ***Seizure types*** | 1) Left focal motor seizures 2) staring episodes 3) GTCs<sup>c</sup> | 1) Right or left focal motor seizures 2) Tonic seizures | none |
| ***Age at last follow up*** | 18 years | 12 years | 5 years |
| ***Brain imaging abnormalities*** |  |  |  |
| ***Polymicrogyria*** | Absent | Present and bilateral sylvian | Present and left sylvian |
| ***Hemimegalencephaly*** | Present (right > left) | Absent but megalencephaly present | Present (left > right) |
| ***Other abnormalities*** | Periventricular T1 hyperintensities; T2 FLAIR hyperintensities in right frontal horn, right peritrigonal areas | Bifrontal increased cortical thickness | Bilateral periventricular white matter abnormalities; Chiari 1 malformation |
| ***Treatment*** |  |  |  |
| ***Antiseizure medications history*** | Cenobamate, cannabidiol (Epidiolex), clobazam | Felbamate, valproate, clobazam, perampanel | none |
| ***Systemic features*** |  |  |  |
| ***Hemihypertrophy*** | none | none | Left hemifacial > Left hemibody |
| ***Cardiac abnormalities*** | Pulmonary valvular stenosis | no | Pulmonary valve insufficiency, dilated pulmonary arteries |
| ***Capillary malformations*** | Present | Absent | Present |
| ***Obstructive Sleep Apnea*** | no | yes | yes |
| ***Neuromuscular scoliosis*** | Present | Present | Absent |
| ***Other abnormalities*** | Premature adrenarche, horseshoe kidney, chronic constipation | Polydactyly, chronic lung disease, scoliosis, insomnia | growth hormone deficiency |

Clinical phenotypes and location of variants in individuals with mutation in AKT3 and PIK3CA.
<sup>a</sup> Megalencephaly-Polymicrogyria-Polydactyly-Hydrocephalus syndrome
<sup>b</sup> Megalencephaly-capillary malformation
<sup>c</sup> Generalized tonic-clonic seizures

**Figure 1.**
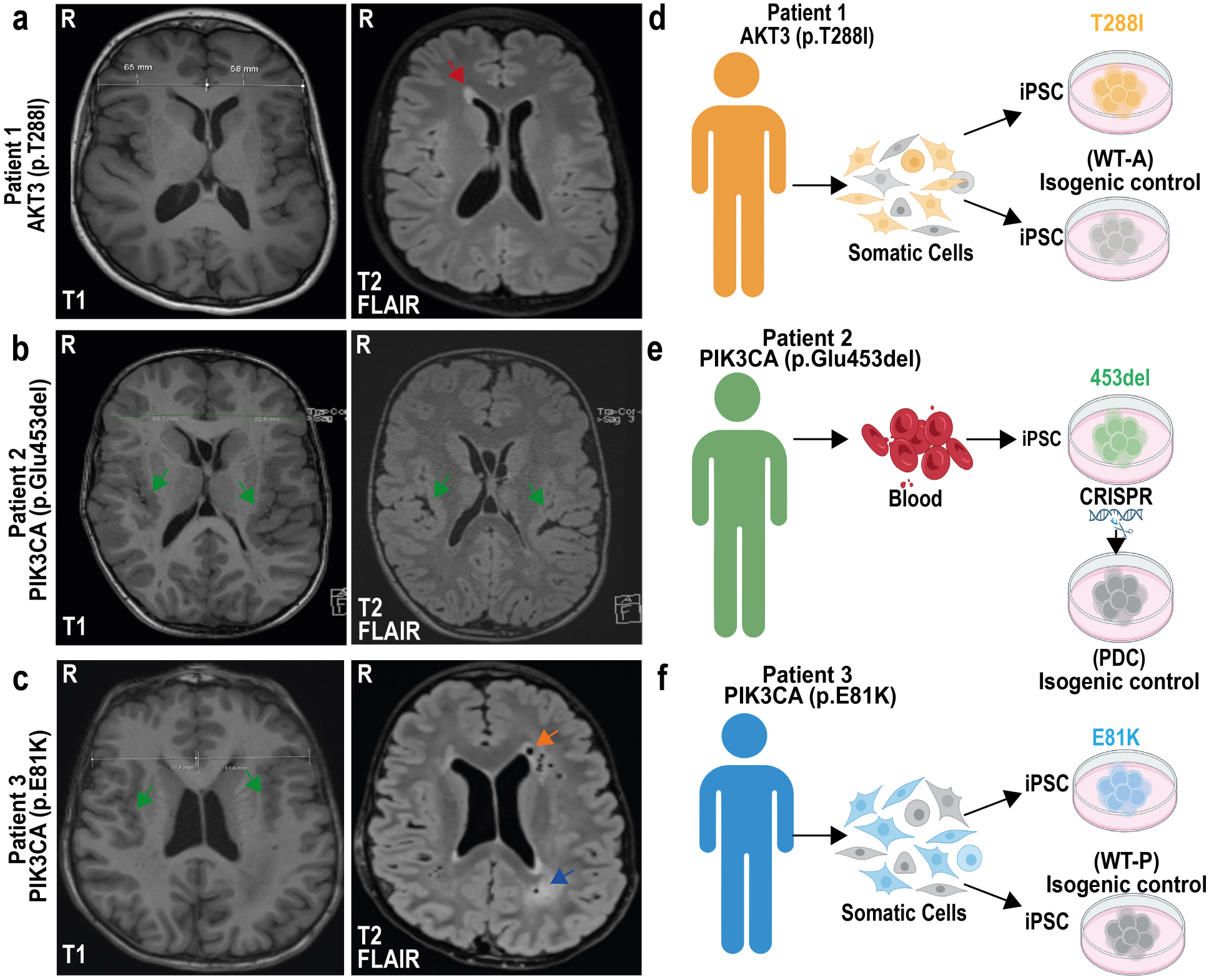
Brain MRI features and generation of isogenic patient-derived iPSC models from megalencephaly and PROS patients. (**a-c**) Neuroimaging characteristics of three patients with *PIK3CA/AKT3*-pathway–related overgrowth disorders. Representative axial T1-weighted (left column) and T2-FLAIR (right column) brain MRI images from (**a**) Patient 1 (AKT3 p.T288I), (**b**) Patient 2 (PIK3CA p.Glu453del), and (**c**) Patient 3 (PIK3CA p.E81K). Images are displayed in radiologic convention; the right hemisphere is labeled (R) in each panel. (**a**) Calipers on T1-weighted images indicate maximal transverse hemispheric width, demonstrating asymmetric hemispheric overgrowth (Patient 1: 65 mm right vs 58 mm left). Red arrow, periventricular T2-FLAIR hyperintensity adjacent to the right frontal horn (Patient 1). (**b, c**) Green arrows, perisylvian polymicrogyria — bilateral in Patient 2 and left-predominant in Patient 3. (**c**) Orange arrow expanded periventricular spaces (Patient 3). Blue arrow left periventricular white matter T2-FLAIR hyperintensities (Patient 3). All patients had persistent cavum septum pellucidum beyond 1 year of age. (**d-f**) Schematic representation of patient derived iPSCs model generation. The (**d**) AKT3-T288I and (**f**) PIK3CA-E81K models were generated from patients with somatic mosaicism for each mutation, generating multiple clonal mutants (T288I and E81K) and isogenic control (WT-A and WT-P) iPSC models. (**e**) The PIK3CA-E453del model was generated from a patient with this germline mutation (453del) and corrected using CRISPR-Cas9 gene editing to generate an isogenic control (PDC).

To elucidate mechanisms that contribute to this megalencephaly-associated pathogenicity, we generated three sets of human induced pluripotent stem cell (iPSC) models. These included models derived from megalencephaly patients with either heterozygous, somatic mosaicism for an *AKT3* mutation (p.T288I) or *PIK3CA* mutation (p.E81K), respectively. As fibroblasts from these patients were mosaic for each mutation, we sequenced reprogrammed clonal iPSC lines to identify multiple isogenic iPSC model pairs with versus without each heterozygous mutation, denoted (T288I versus WT-A or E81K versus WT-P), respectively (**Fig. 1d,f; Supplementary Fig. S1a-f**). The third set of iPSC models was generated from the blood of Patient 2, who carries a PROS-associated heterozygous, germline *PIK3CA* mutation (p.E453del), hereafter referred to as 453del, while we derived its isogenic control model (PDC) by using CRISPR/Cas9 base editing to correct the mutation (**Fig. 1e; Supplementary Fig. S1a-b,g-h**).

### Megalencephaly-associated mutation in *PI3K/AKT* increases progenitor proliferation and *mTOR* signaling

To elucidate the impact of mutation in the *PI3K/AKT/mTOR* signaling cascade, we specified our newly established iPSC models (*AKT3* T288I, *PIK3CA* 453del and E81K) into neural progenitors with either a dorsal (D-NPC) or ventral (V-NPC) telencephalic identity (**Fig. 2a-b**). Beginning with the *AKT3* T288I model, we observed a significant increase in the relative outgrowth from plated T288I D-NPC spheres by D12 (**Fig. 2c**), suggesting increased D-NPC proliferation. To test this hypothesis, we performed both an EdU pulse chase assay to detect the fraction of cells that transited S-phase and Ki67 to define the immunopositive cell fraction, finding significant increases (17-24%) in the fraction of both EdU and Ki67 immunopositive T288I D-NPCs (**Fig. 2d**). 453del D-NPCs also exhibited increased neurosphere outgrowth (**Fig. 2e**) and increases in the EdU and Ki67 immunopositive cell fraction (**Fig. 2f**). By contrast, neither outgrowth nor proliferation of E81K D-NPCs was changed (**Supplementary Fig. S2a-b**). Instead, we found similar increases in both neurosphere outgrowth and proliferation of E81K V-NPCs (**Fig. 2g-h**), a phenomenon not seen for either T288I or 453del model V-NPCs (**Supplementary Fig. S2c-d**). Further supporting these findings, we observed significant increases in mRNA expression levels of the proliferation markers Ki67 and MCM2 (**Fig. 2i**) and a ∼1.3-2.6-fold increase in protein levels of the mitotic marker phospho-histone H3 (PH3) in T288I and 453del D-NPCs and E81K V-NPCs (**Fig. 2j; Supplementary Fig. S2j**). To determine whether this increased proliferation affected NPC specification, we next analyzed either mRNA or protein levels of pan-NPC (*SOX2, NESTIN*), D-NPC (*PAX6, TBR2*), and V-NPC (*ASCL1, NKX2.1*) markers, finding no consistent change in the fraction of NPCs expressing these markers across the pairs of mutant and isogenic control megalencephaly models (**Supplementary Fig. S2e-i**). Together these data suggest that the brain overgrowth observed in megalencephaly patients involves increased proliferation of NPCs carrying T288I, 453del and E81K mutations, but with no change in global or regional NPC lineage specification (**Supplementary Fig. S2e-i**).

**Figure 2.**
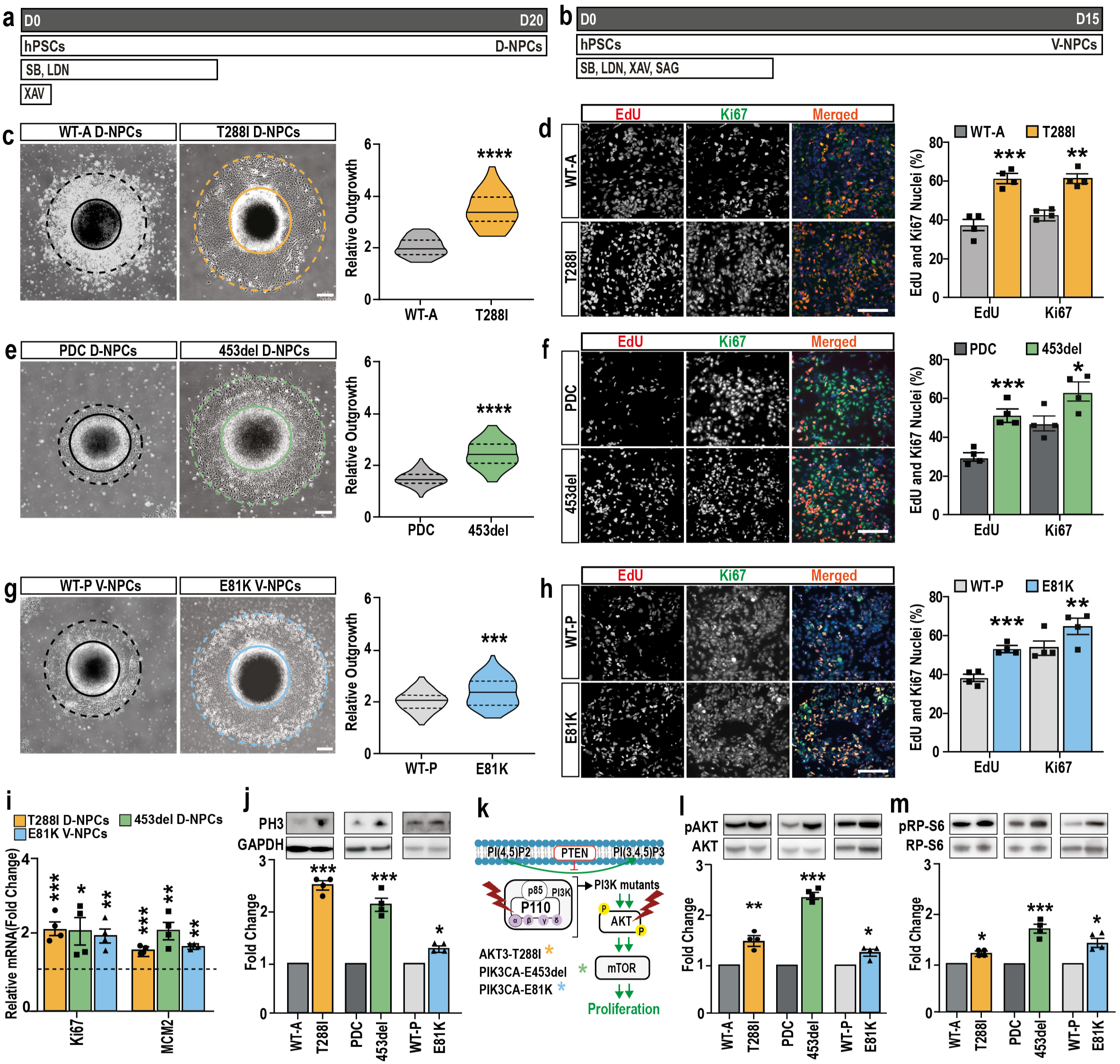
Mutations in PIK3CA/AKT3 cause increased proliferation and upregulation of *mTOR* signaling in neural progenitor cells. (**a-b**) Schematic representation of iPSC specification into neural progenitor cells (NPCs) with dorsal (**a,** D-NPC) or ventral (**b,** V-NPC) telencephalic character by D20 and D15, respectively. (**c-h**) NPC outgrowth and proliferation were assessed. (**c, e, g**) Representative images and quantification of plated neurosphere size (bold line) and outgrowth (dotted line) during the specification of (**c**) T288I D-NPCs, (**e**) 453del D-NPCs and (**g**) E81K V-NPCs and (**d, f, h**) representative images and quantification of the EdU and Ki67 immunopositive fraction of (**d**) T288I D-NPCs, (**f**) 453del D-NPCs and (**h**) E81K V-NPCs, versus their isogenic controls. (**i-j**) Quantification of changes in (**i**) Ki67 and MCM2 mRNA level and (**j**) protein expression of the mitotic marker phosphorylated Histone H3 (Ser10) in NPCs. (**k**) Representation of mutations in the *PI3K* pathway and their downstream consequences. (**l-m**) Representative immunoblot images and quantification of the relative abundance of (**l**) p-AKT (S473) and (**m**) S6 Ribosomal protein (Ser240/244) in D-NPCs (T288I, 453del) and V-NPCs E81K versus isogenic controls). Data is represented as mean +/− SEM with individual biological replicates indicated (**d,f,h,i,j,l,m**) or as distributions with median (bold line) and upper and lower quartiles (dotted lines) indicated (**c,e,g**) and was analyzed by two-tailed Mann-Whitney test on individual neurospheres (c,e,g; n=80-101 neurospheres per group from 4 biological replicates) or by two-tailed unpaired Student’s T-Test on biological replicate means versus isogenic controls (**d,f,h-j,l,m**). n=4 n=3-4 biological replicate experiments for all conditions, pValues: *p<0.05; **p<0.01; ***p<0.001; ****p<0.0001. Scale bars=100 µm (**c,e,g**), 50 µm (**d,f,h**).

Given the central role of the *PI3K/AKT/mTOR* pathway in regulating cell growth and proliferation (**Fig. 2k**), we next sought to determine whether these megalencephaly mutation-associated increases in proliferation involved alteration of this signaling axis. Indeed, we identified elevated phosphorylation of both *AKT* (residue S-473) and the mTOR target ribosomal protein S6 (RP-S6, S240/244) in T288I and 453del D-NPCs and in E81K V-NPCs (**Fig. 2l-m; Supplementary Fig. S2j**). While these data highlight increased *PI3K/mTOR* signaling, there were no substantial changes in total *mTOR* and *AKT* protein levels nor apoptotic cell death, as measured by cleaved caspase-3, in these mutational models (**Supplementary Fig. S2j-n**), confirming that the increased *PI3K/AKT/mTOR* signaling associated with these megalencephaly-associated mutations corresponds with increased NPC proliferation.

### Megalencephaly patient-derived T288I, 453del, and E81K cortical excitatory neurons exhibit altered maturation

To examine how NPC hyperproliferation caused by megalencephaly-associated mutation impacts neuronal maturation and function, we differentiated T288I, 453del, and E81K D-NPCs, with their isogenic control models, into glutamatergic cortical excitatory neurons (cEX) (**Fig. 3a**), assessing these for hallmarks of synapse formation and neuronal activity. On day (D) 50, these patient-derived T288I, 453del and E81K cEXs exhibited a significant reduction in protein levels of the pre-synaptic-marker *SYN1* and post-synaptic marker *PSD95* (**Fig. 3b-c**). This corresponded with decreased numbers of colocalized *SYN1*- and *PSD95*-immunopositive synaptic puncta in T288I, 453del and E81K cEXs versus isogenic controls across all models, suggesting impaired synaptic organization and maturation (**Fig. 3d-i**). By contrast, parallel transcriptional analyses by RT-qPCR showed altered expression of synaptic, glutamatergic signaling, and ion channel-related genes across these cEXs models, with the most consistent changes observed in T288I cultures. T288I cEXs showed significant increases in multiple synaptic genes (*PSD95, SYN1, SYP*), glutamatergic signaling components (*GRIN1, GRIN2A, GRIN2B, GRIA1, VGLUT1, VGLUT2*), and ion channel-related genes (*SCN9A, KCNB2*). Gene expression changes in E81K and 453del cEXs were more selective, with some genes showing no significant change or opposite directional effects (**Supplementary Table S3**), suggesting that expression of these genes may undergo a compensatory increase in the T288I, 453del and E81K mutant derived cEXs. Taken together, these data suggest that megalencephaly-associated mutations cause deficits in neuronal maturation.

**Figure 3.**
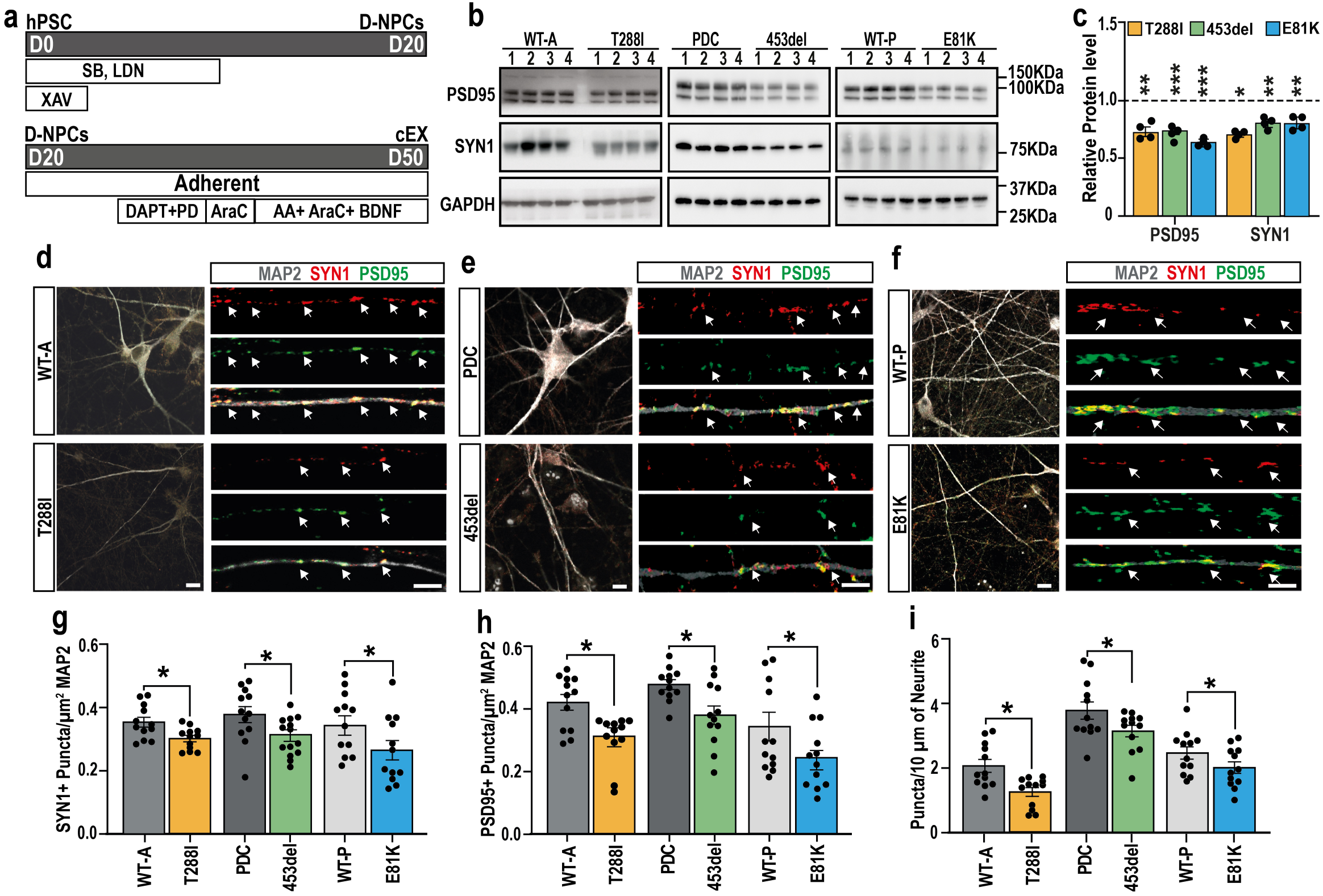
Megalencephaly associated mutations T288I, 453del and E81K disrupt neuronal maturation and impair synapse formation. (**a**) Experimental schematic for generating cortical excitatory neurons (cEX) from dorsally patterned neural progenitors (D-NPCs). (**b-c**) Representative immunoblot images (**b**) and quantification (**c**) of relative pre-synaptic *SYN1* and post-synaptic *PSD95* protein levels in T288I, 453del and E81K cEX neurons compared to their isogenic controls. (**d-f**) Representative immunofluorescence images and (**g-i**) quantification of *SYN1* and *PSD95* in (**d**) T288I, (**e**) 453del and (**f**) E81K cEXs; and quantification of (**g**) *SYN1* and (**h**) *PSD95* puncta density and (**i**) colocalized puncta *SYN1/PSD95* in D50 cEXs. Immunoblot data (**c**) are represented as mean ± SEM of protein levels relative to the isogenic control (set to 1, dashed line), with individual biological replicates indicated, and were analyzed by two-tailed unpaired Student’s T-Test versus isogenic controls. For puncta quantification (**g–i**), small points represent individual images, and bar graphs represent the mean of each biological replicate; statistical analysis was performed on biological replicate means using a Student’s T-Test versus isogenic controls. n=3-4 biological replicate experiments for all conditions, *pValue<0.05 and **pValue<0.01. Scale bars=100 µm (left) and 10 µm (right) (**d-f**).

### Mutations associated with megalencephaly dysregulate neuronal network activity in induced glutamatergic-like neurons

Given the critical role of synaptic organization in coordinating neuronal communication and maintaining stable network activity, we next examined whether the reduced expression of pre- and post-synaptic markers *SYN1* and *PSD95* in T288I, 453del and E81K neurons (**Fig. 3**) alters neuronal activity and neuronal network dynamics. For this, we used doxycycline-inducible NGN2 overexpression to derive cortical excitatory-like iGlut neurons, a time-efficient and scalable neuronal platform for testing functional alterations in these patient derived iPSC models (p.T288I, p.E81K, p.453del) and analyzed neuronal and network function by high-density multielectrode array; experimental scheme and definitions of HD-MEA matrices assessed are described in **Fig. 4a** and **Supplementary Table S4**. Neuronal activity was initially assessed at three time points at 5-day intervals (D35, D40 and D45; **Supplementary Fig. S3**). As the most pronounced differences were observed at D45, all subsequent analyses, including drug treatment experiments, were conducted at this time point. The megalencephaly model iGlut neurons showed a significant increase in the mean firing rate (MFR) compared with their isogenic controls (**Fig. 4b-d**), which coincided with a significant increase in neuronal bursting frequency across all the three models (**Fig. 4e-g**), suggesting that megalencephaly-associated mutations cause elevated neuronal activity. In assessing these models across the developmental time course 453del iGlut neurons displayed increased MFR from D35 and elevated bursting frequency from D40 onward, whereas T288I iGlut neurons diverged from WT-A controls only at D45 (**Supplementary Fig. S3a-f**). By contrast, E81K iGlut neurons exhibited reduced MFR and bursting frequency relative to WT-P controls at D35, but surpassed control levels by D40-D45 (**Supplementary Fig. S3c,f**), suggesting a maturation-dependent shift in neuronal activity. Consistent with the increase in bursting frequency, the inter-burst interval (IBI) was significantly reduced in 453del and E81K iGlut neurons at D45, with a similar trend observed in T288I neurons, whereas the inter-spike interval (ISI) within bursts remained unchanged (**Supplementary Fig. S3g-lf**). Source data for all HD-MEA measurements are provided in **Supplementary Source Data 2**.

**Figure 4.**
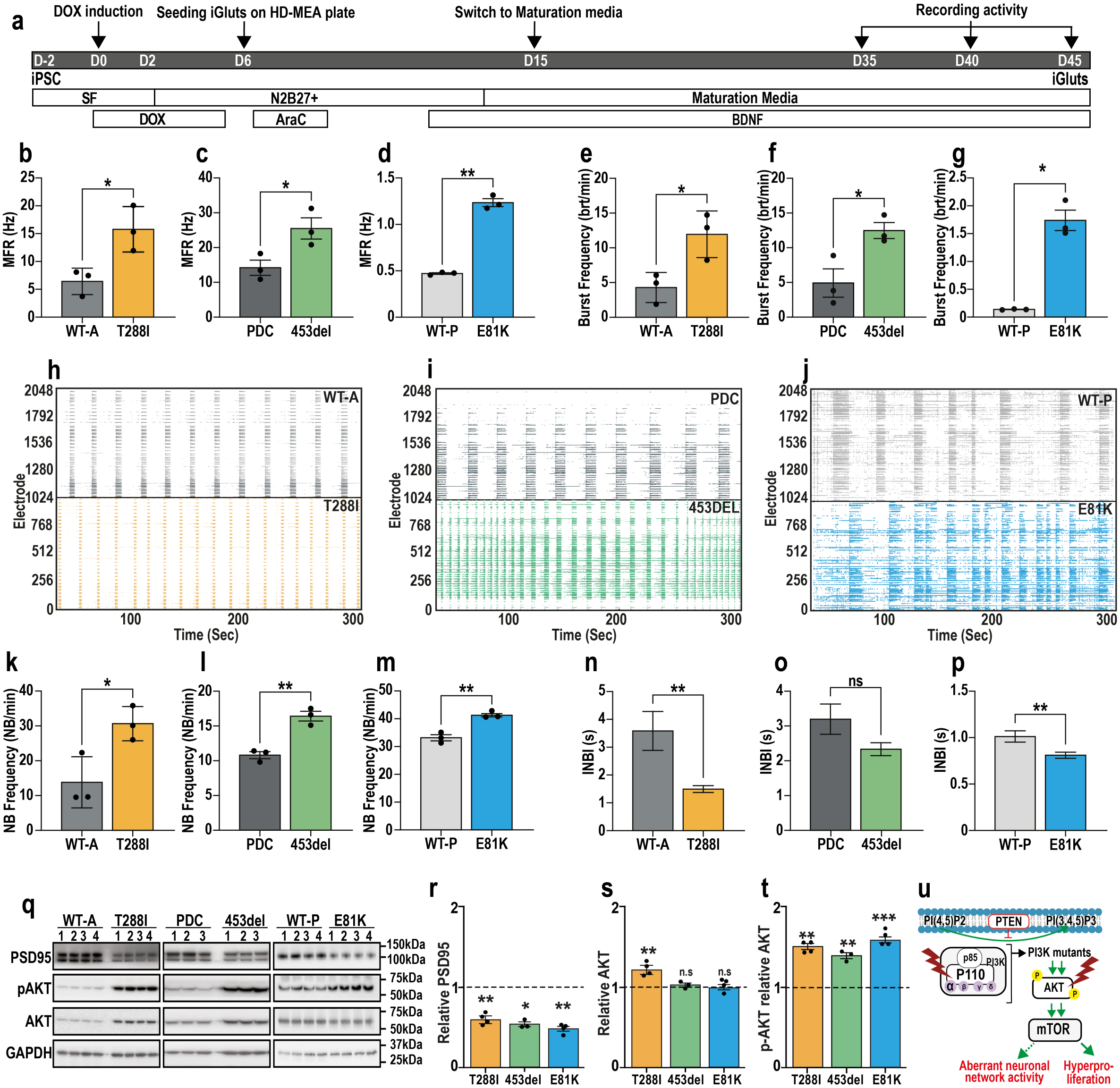
Megalencephaly patient-derived iGluts exhibit neuronal network alterations. (**a**) Schematic of experimental design for doxycycline (DOX)-inducible NGN2 overexpression to derive iGluts from patient derived iPSCs and isogenic controls and conduct functional analysis by HD-MEA on days (D) 35, 40, and 45. (**b-g**) Quantification of (**b-d**) mean firing rate (MFR) and (**e-g**) electrode bursting frequency in (**b, e**) T288I, (**c, f**) 453del and (**d, g**) E81K iGlut cultures versus their isogenic controls at D45. (**h-j**) Representative raster plots visualizing network burst patterns from 1024 electrodes for 5 minutes (300 s) window from 10-min recordings, assessing neuronal network alterations in patient-derived iGluts 45 days of differentiation. Development of altered network bursting in T288I-, 453del- and E81K iGluts with high frequency and reduced inter burst intervals are shown in lower panels of raster plot compared to their isogenic control iGluts represented in upper panels (**h**) WT-A, (**i**) PDC and (**j**) WT-P. (**k-p**) Quantification of (**k-m**) network burst (NB) frequency and (**n-p**) inter-network burst interval (INBI) in (**k, n**) T288I, (**l, o**) 453del and (**m, p**) E81K iGluts compared to their isogenic controls at D45. (**q**) Representatives immunoblot images and (**r-t**) quantification of relative abundance of (**r**) *PSD95*, (**s**) pan-*AKT* and (**t**) *phosphorylated AKT* (S473) levels in T288I, 453del, and E81K iGluts, normalized to GAPDH, and with (**t**) phosphorylated *AKT* (S473) levels normalized to pan-AKT. (**u**) Schematic showing how these PIK3CA and AKT3 mutations affect proliferation and neuronal network activity. HD-MEA data (**b-g, k-m**) are represented as mean +/− SEM with individual MEAs indicated and was analyzed by two-tailed Welch’s t-test versus isogenic controls; INBI (**n-p**) is represented as mean +/− SEM of individual network-burst intervals pooled from three MEAs per condition and was analyzed by two-tailed Welch’s t-test. Immunoblotting data is represented as mean +/− SEM with individual biological replicates indicated and was analyzed by Students T-Test versus isogenic controls (**r,s,t**). n=3-4 biological replicate experiments for all conditions, pValues: *p<0.05; **p<0.01; ***p<0.001; ****p<0.0001.

Given the increased bursting across all mutant lines, next we examined neuronal network properties, finding that disease-associated iGlut bursting behavior across the neuronal network showed significantly increased network burst frequency (**Fig. 4h-m**) with a correspondingly reduced inter-network burst interval (INBI) in T288I and E81K iGluts and a similar trend in 453del iGluts relative to their isogenic controls (**Fig. 4n-p**). Across D35 to D45, T288I and 453del iGluts showed increased NB frequency and reduced INBI from the earliest time point (**Supplementary Fig. S4a-b, d-e**), while E81K iGluts again showed reduced NB frequency at D35 that reached or exceeded control levels by D40-D45 (**Supplementary Fig. S4c,f**). Network bursts were also significantly shorter in all three models at D45, whereas the number of spikes per network burst was not significantly altered (**Supplementary Fig. S4g-l**), suggesting that megalencephaly-associated mutation causes neuronal dysfunction, which may promote recruitment of neuronal populations into more frequent and shorter bursts. Together, these data demonstrate that both neuronal bursting and neuronal network bursting in T288I, 453del, and E81K iGluts occur more frequently, indicating increased excitability and synchronization of network activity.

As network synchronization is essential for precise control of excitatory pre- and postsynaptic signaling^29^, changes in the excitatory synapse structure may contribute to this altered network behavior in T288I-, 453del- and E81K-iGluts. Therefore, we investigated whether the decrease in *PSD95* protein levels detected in these patient-derived excitatory neurons extended to other key components of excitatory postsynaptic signaling. We found that *PSD95* and *AMPA* receptor protein levels were consistently reduced across all genetically distinct megalencephaly iGlut models relative to their isogenic controls, while phospho-AMPA receptor levels (normalized to total AMPA receptor) showed no substantial change across models, with a modest reduction only in T288I iGluts, indicating a shared impairment of excitatory postsynaptic signaling (PSD95, **Fig. 4q-r**; AMPA and phospho-AMPA receptor, **Supplementary Fig. S4m-o**), consistent with the role of PSD95 in stabilizing and anchoring *AMPA* receptors at excitatory synapses^30,31^. To account for differences in total *AKT* abundance, *AKT* (S473) was normalized to total *AKT* and quantified as the *pAKT/AKT* ratio (**Fig. 4q, s-t**); this remained consistently increased in all of these models, indicating that the elevated *mTOR/AKT* signaling resulting from megalencephaly and PROS associated mutations is accompanied by impaired expression of components needed for excitatory synaptic maturation, postsynaptic scaffold organization, and glutamatergic receptor regulation and is likely to contribute to the aberrant neuronal network activity (**Fig. 4u**).

### Pharmacological inhibition of *PI3K* normalizes megalencephaly-associated hyperproliferation in neural progenitors

Given the availability of pharmacological inhibitors targeting the *PI3K/AKT/mTOR* pathway, we next tested whether these compounds could normalize the megalencephaly mutation-associated D-NPC hyperproliferation by screening candidate small-molecule inhibitors targeting different aspects of the *PI3K/AKT/mTOR* signaling axis; these included *PI3K* inhibitors with specificity for each *PI3K* isoform *(α, β, γ*, and *δ)* and inhibitors that directly or indirectly target *mTOR* (**Fig. 5a**). As an initial test, we treated T288I and isogenic control D-NPCs with both a low and high dose (**Supplementary Table S1**) of each compound for 48 hours, finding little effect of any compound at low doses (**Supplementary Fig. S5a**), while all caused decreased proliferation in T288I D-NPC at high doses (**Fig. 5b**). Furthermore, while most compounds had little effect on isogenic control D-NPC proliferation even at higher doses, both dual *PI3K/mTOR* inhibitors (PI-103, GSK1059615) and the two *mTOR*-specific inhibitors (rapamycin and KU-0063794) significantly reduced proliferation in isogenic control WT-A D-NPCs, although to a lesser extent than in T288I D-NPCs (**Fig. 5b**). These results support pharmacological inhibition of the *PI3K/AKT/mTOR* signaling axis as a viable path to normalizing megalencephaly-associated progenitor hyperproliferation.

**Figure 5.**
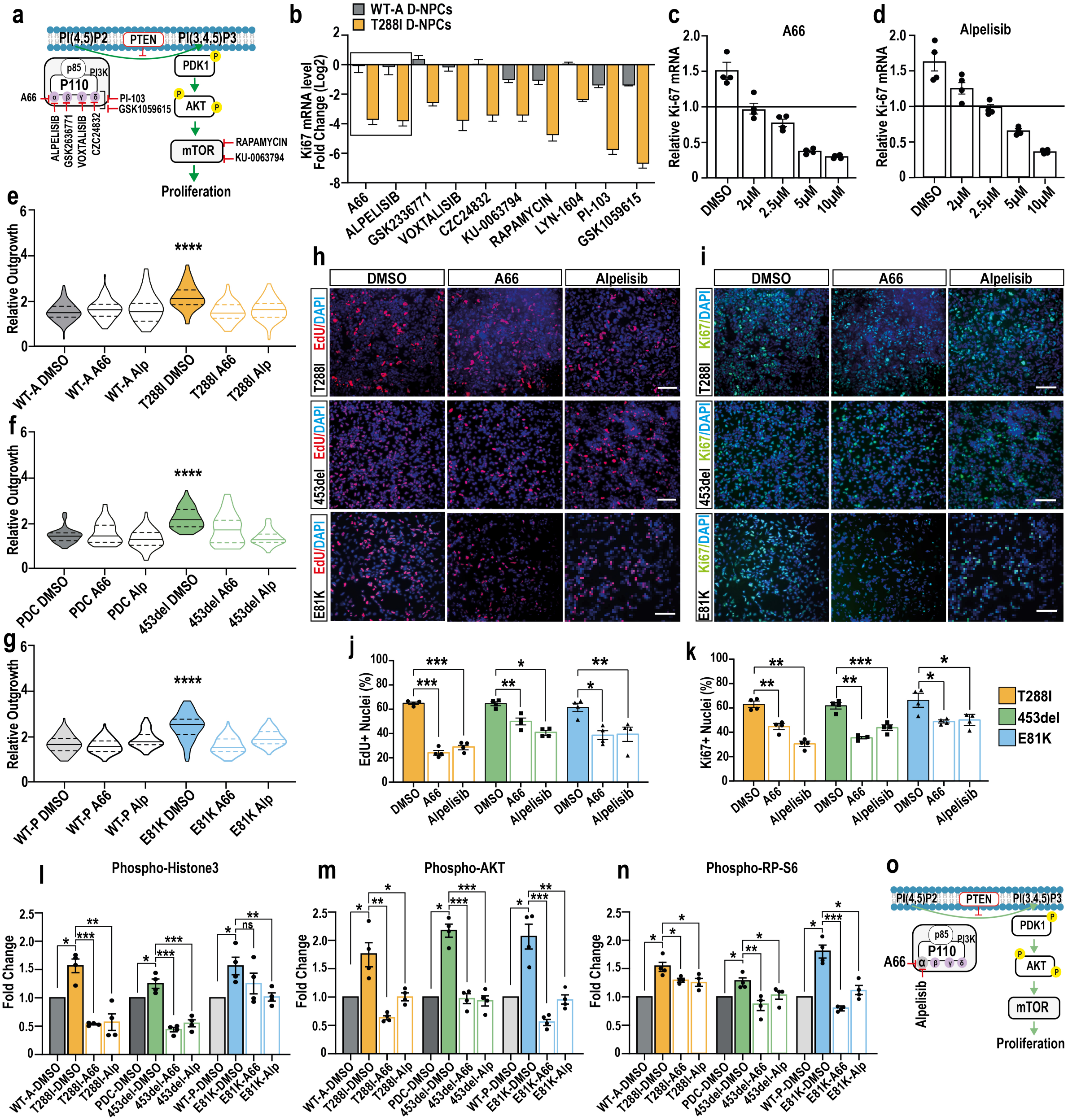
Pharmacological inhibition of the α subunit of *PI3K* normalizes overgrowth-related hyperproliferation in patient derived iPSC. (**a**) Schematic depicting the *PI3K* subunits α, β, γ, and δ, dual inhibitors of *PI3K/mTOR*, and selective inhibitors. (**b**) Targeted screen of *PI3K/mTOR* antagonists in T288I and WT-A D-NPCs, with the fold change (Log2) in Ki67 mRNA levels determined relative to the DMSO vehicle control. (**c–d**) Dose-dependent effects of (**c**) A66 and (**d**) Alpelisib on T288I D-NPCs identified minimal effective concentrations. (**e-g**) Violin plots depict neurosphere overgrowth quantification during specification of (**e**) T288I D-NPCs, (**f**) 453del D-NPCs, and (**g**) E81K V-NPCs under chronic A66 and alpelisib treatment, with values normalized to their respective isogenic DMSO controls. (**h-k**) Representative images and quantification of (**h,j**) EdU and (**i,k**) Ki67 immunopositive T288I (upper panel) and 453del D-NPCs (middle panel) and E81K V-NPCs (lower panel). (**l-n**) Quantification of (**l**) Phospho-Histone3, (**m**) phosphorylated AKT (p-S473), and (**n**) S6 Ribosomal protein (p-Ser240/244) in T288I and 453del D-NPCs and E81K V-NPCs. (**o**) Schematic representation of the effect of alpelisib and A66 on the *PI3K/AKT/mTOR* pathway and cell proliferation. Data is represented as mean +/− SEM with individual biological replicates indicated (**c-d,j-n**) or as distributions with median (bold line) and upper and lower quartiles (dotted lines) indicated (**e-g**) and was analyzed by Kruskal-Wallis test with Dunn’s multiple comparisons test versus isogenic DMSO controls (e-g; n=80 neurospheres per group from 4 biological replicates), by two-way ANOVA with Dunnett’s multiple comparisons test versus DMSO (**j-k**), or by two-tailed unpaired Students T-Test. n=3-4 biological replicate experiments for all conditions, pValues: *p<0.05; **p<0.01; ***p<0.001; ****p<0.0001. Scale bars=50 µm (**h-i**).

Most PROS mutations have convergent effects on the α subunit of *PI3K*^8^, while we found that the p110α-selective inhibitors (alpelisib and A66) could reverse megalencephaly-associated hyperproliferation; therefore, we focused on these compounds for further study (**Fig. 5b**). We titrated the dose of both compounds, finding concentrations of A66 (2μM) and alpelisib (2.5μM) that reduced T288I D-NPC hyperproliferation to control levels, as measured by Ki67 expression levels (**Fig. 5c-d**, box). Using the minimal effective doses of A66 (2μM) and alpelisib (2.5μM) able to normalize hyperproliferation, we next treated all three pairs of megalencephaly and isogenic control NPCs (T288I and 453del D-NPCs and E81K V-NPCs) with each compound chronically from D6 of dorsal and ventral NPC specification from iPSCs (**Supplementary Fig. S5b-c**), finding that by D12 both A66 and alpelisib could effectively normalize the extent of NPC sphere outgrowth to that of controls for all three megalencephaly models (**Fig. 5e-g; Supplementary Fig. S5d-f**). We further found that treatment with these compounds reversed NPC hyperproliferation, with both EdU pulse chase assay and Ki67 immunostaining showing significant reduction in the fraction of proliferating cells in the megalencephaly models relative to vehicle (DMSO)-treated cultures (**Fig. 5h-k; Supplementary Fig. S5g-j**). Likewise, alpelisib reduced the elevated phospho-Histone 3 (PH3) expression observed in megalencephaly-associated NPCs to isogenic control levels in T288I and E81K NPCs and below control levels in 453del NPCs, while A66 reduced PH3 below control levels in T288I and 453del NPCs but did not significantly reduce PH3 in E81K NPCs (**Fig. 5l; Supplementary Fig. S5k-m**). Finally, we examined signaling through the *PI3K/AKT/mTOR* axis in these models with versus without A66 or alpelisib treatment, finding that both compounds significantly reduced *AKT* phosphorylation and normalized relative RPS6 phosphorylation to control levels (**Fig. 5m-n; Supplementary Fig. S5k-m**). Together, these data show that selective p110α inhibition can effectively reverse megalencephaly-associated hyperproliferation and acts by inhibiting signaling through the *PI3K/AKT/mTOR* signaling axis (**Fig. 5o**).

### Chronic inhibition of PI3K p110α with alpelisib normalizes neuronal network activity in patient-derived iGluts

Since we found that selective *PI3K p110α* inhibition suppressed hyperactive *PI3K/AKT/mTOR* signaling and reversed neural progenitor hyperproliferation in megalencephaly patient-derived iPSC models (**Fig. 5**), we next asked whether sustained pharmacological inhibition of *PI3K* signaling could also normalize megalencephaly-associated alterations of neuronal and neuronal network bursting activity. To test this, we chronically treated T288I and 453del iGluts with A66 (2μM), alpelisib (2.5μM) or rapamycin (10 nM) from D15-D45, measuring neuronal activity by HD-MEA at D45. The E81K model was subsequently tested with alpelisib only. Treatment with vehicle DMSO alone did not alter MFR, bursting frequency or INBI relative to untreated mutant iGluts in any of the three models (**Supplementary Fig. S6**), confirming that comparisons with DMSO-treated cultures reflect the effect of each compound. Notably, alpelisib significantly reduced the elevated MFR and burst frequency of T288I, 453del, and E81K iGluts relative to DMSO-treated cultures (**Fig. 6a-f**). By contrast, A66 and rapamycin produced less consistent effects on neuronal activity in the T288I and 453del models; both compounds reduced MFR in 453del iGluts, but neither significantly altered MFR in T288I iGluts or bursting frequency in either model (**Fig. 6a-b,d-e**). Overall, these findings demonstrate that chronic inhibition of PI3K p110α with alpelisib consistently reverses the elevated neuronal firing and bursting in megalencephaly patient-derived iGluts.

**Figure 6.**
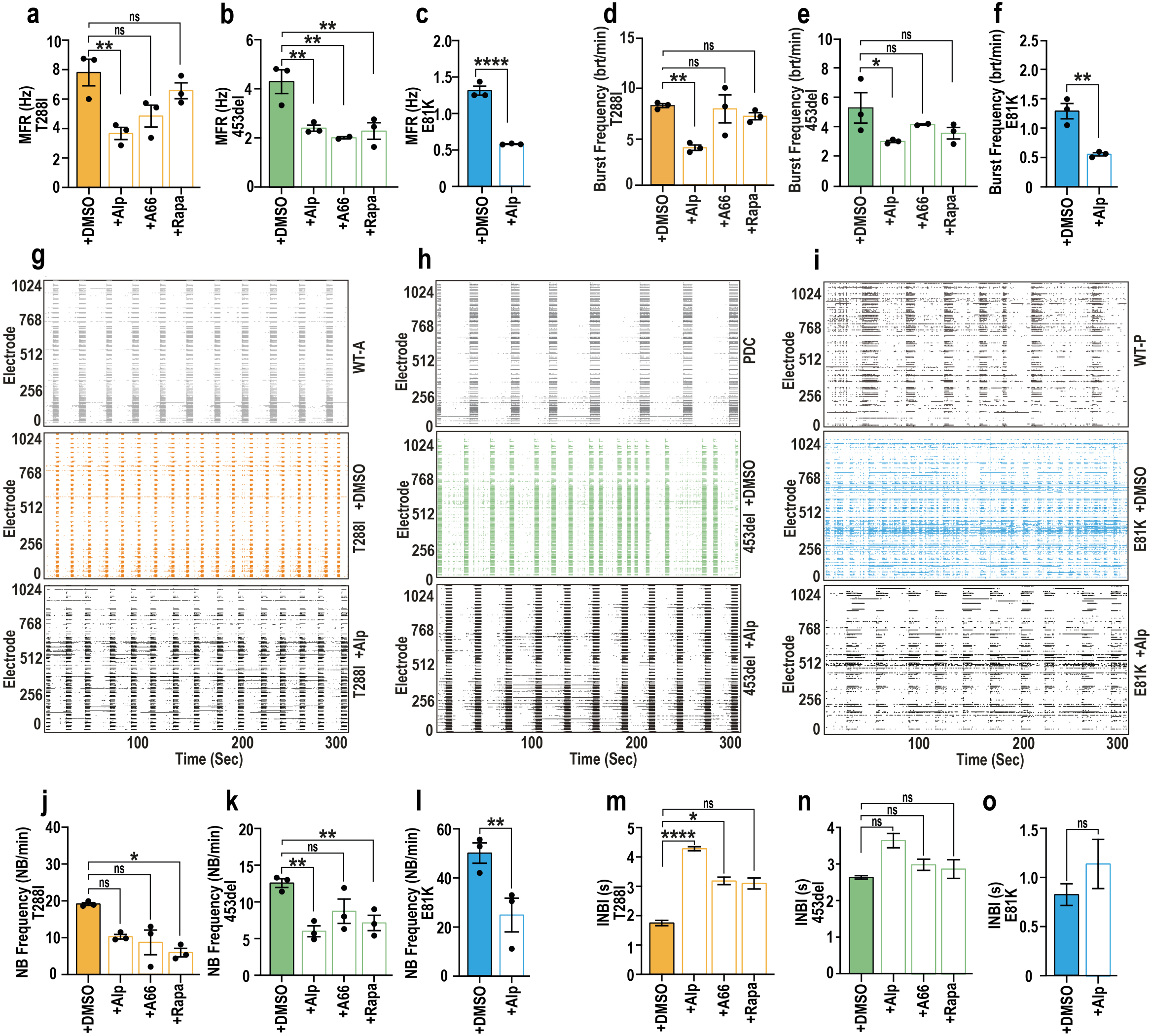
Chronic inhibition of *PI3K p110α* rescues neuronal network alteration in patient-derived iGluts. (**a-f**) Quantification of (**a-c**) mean firing rate (MFR) and (**d-f**) electrode bursting frequency in (**a, d**) T288I and (**b, e**) 453del iGluts chronically treated with vehicle (DMSO), alpelisib (Alp), A66 or rapamycin (Rapa), and in (**c, f**) E81K iGluts treated with DMSO or alpelisib, at D45. (**g-i**) Representative raster plots showing synchronized network burst patterns in (**g**) T288I-, (**h**) 453del and (**i**) E81K iGluts chronically treated with vehicle control DMSO (middle panel) and *PI3K p110α* inhibitor alpelisib (bottom panel) versus their isogenic controls (WT-A, PDC and WT-P; upper panels) at D45. Raster plots show a representative 5-min (300 s) window from 10-min recordings at D45 on 2,304-electrode chips (1,024 electrodes displayed). (**j-o**) Quantification of (**j-l**) network burst (NB) frequency and (**m-o**) inter-network burst interval (INBI) in (**j, m**) T288I, (**k, n**) 453del and (**l, o**) E81K iGluts at D45. Data in (**a-f, j-l**) are represented as mean +/− SEM with individual MEAs indicated and were analyzed by ordinary one-way ANOVA with Šídák’s multiple comparisons test (isogenic control versus mutant, mutant versus DMSO, and each compound versus DMSO); INBI (**m-o**) is represented as mean +/− SEM of individual network-burst intervals pooled from three MEAs per condition and was analyzed by the same tests. n=3 independent differentiations per condition, except 453del + A66 (n=2). pValues: *p<0.05; **p<0.01; ***p<0.001; ****p<0.0001; ns=not significant.

We next investigated whether alpelisib treatment could also reverse the abnormal network bursting characteristics of the megalencephaly iGluts (**Fig. 4h-p**). Although DMSO treatment alone modestly reduced NB frequency in T288I iGluts, it did not alter NB frequency in 453del or E81K iGluts (**Supplementary Fig. S6**). Chronic treatment with alpelisib significantly lowered the elevated NB frequency in 453del and E81K iGluts, with a similar trend in T288I iGluts (**Fig. 6g-l**), and increased the reduced INBI in T288I iGluts, with a similar trend in 453del and E81K iGluts (**Fig. 6m-o**). Rapamycin also reduced NB frequency in T288I and 453del iGluts, while A66 increased INBI in T288I iGluts but did not significantly alter NB frequency in either model (**Fig. 6j-k,m-n**), suggesting that direct inhibition of *mTOR* with rapamycin, or of P110α with A66, only partially counteract the consequences of constitutive *PI3K* pathway activation on neuronal network function; by contrast, chronic inhibition of *PI3K p110α* using alpelisib normalized features of megalencephaly-related neuronal network bursting more consistently across all three models than treatment with A66 or rapamycin.

### Alpelisib treatment reverses the altered expression of pre- and post-synaptic proteins in megalencephaly patient-derived iGluts

Next, we asked whether the improvement in neuronal bursting and network function following alpelisib treatment was accompanied by reversal of the synaptic protein deficits observed in patient derived iGluts (**Fig. 3**). Chronic treatment with alpelisib significantly increased the protein level of *SYN1* and *PSD95* and their colocalization in patient-derived iGluts compared to their DMSO control (**Fig. 7a-f**). Immunoblotting analysis demonstrated that chronic alpelisib treatment significantly increased *PSD95* and *AMPA* receptor protein levels across T288I, 453del and E81K iGluts, relative to DMSO-treated iGluts (**Fig. 7g-h**). Our data showed marked reduction in phosphorylated *AKT* levels, confirming effective suppression of increased *PI3K/AKT* signaling, with no significant change in total *AKT* levels in T288I and E81K iGluts (total AKT was modestly reduced in 453del iGluts). By contrast, phosphorylated *AMPA* receptor levels, normalized to total AMPA, were not significantly changed by treatment, indicating that alpelisib restores the abundance of postsynaptic scaffold and receptor proteins without detectably altering AMPA receptor phosphorylation (**Fig. 7g-i**).

**Figure 7.**
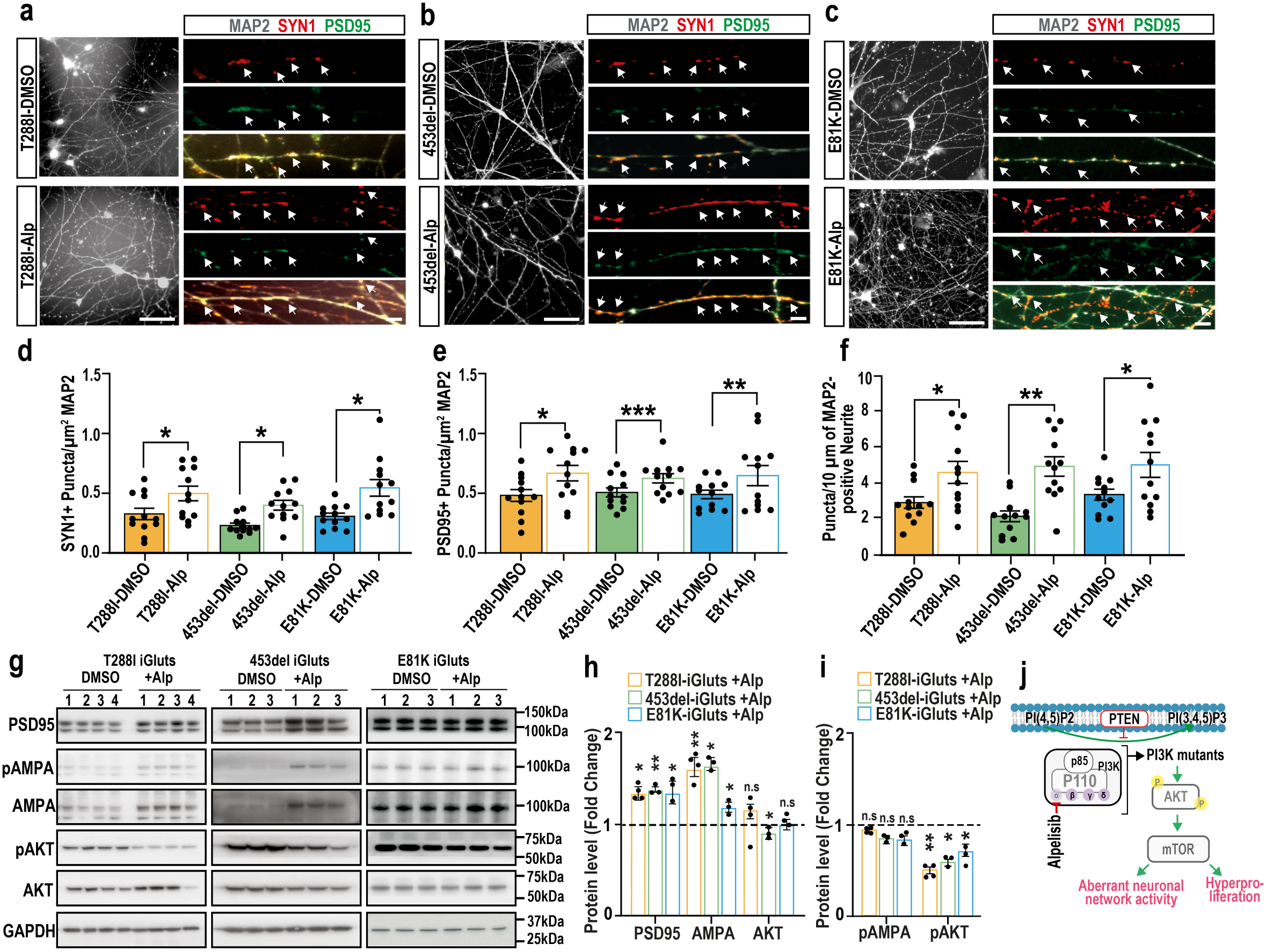
Alpelisib treatment reverses the diminished protein expression of pre- and post-synaptic markers in iGlut neurons. (**a-f**) Representative immunofluorescence images and quantification of *SYN1* and *PSD95* in (**a**) T288I, (**b**) 453del and (**c**) E81K iGluts with quantification of (**d**) *SYN1* and (**e**) *PSD95* puncta density and (**f**) colocalized *SYN1/PSD95* puncta. (**g-i**) Representative immunoblot images (**g**) and quantification of relative abundance of (**h**) *PSD95, AMPA* and pan-*AKT* levels, normalized to *GAPDH*, and (**i**) phosphorylated *AMPA* (S845) and *AKT* (S473) levels, normalized to their total protein levels in T288I, 453del, and E81K iGluts. (**j**) Schematic representation of how chronic alpelisib treatment modulates *PI3K/AKT* signaling to reverse some pathogenesis-associated consequences. In (**d–f**), small points represent individual images and bars represent the mean ± SEM of biological replicate means; in (**h–i**), points represent individual biological replicates. Data were analyzed by two-tailed unpaired Student’s t-test on biological replicate means versus DMSO-treated iGluts (**d–f, h–i**). n=3–4 biological replicate experiments for all conditions, *pValue<0.05, **pValue<0.01 and ***pValue<0.001. Scale bars=100 and 10 µm (**a,b,c**).

Together, these findings indicate that hyperactivation of *PI3K/AKT/mTOR* signaling disrupts not only neuronal network bursting patterns but also the molecular organization of excitatory synapses. Conversely, reversal of altered neuronal network function by alpelisib occurred in parallel with increased expression of *PSD95* and *AMPA* receptors, suggesting that pathological *PI3K* signaling impairs excitatory synaptic homeostasis, while some compounds that modulate the activity of this pathway can both normalize levels of synaptic proteins and also contribute to the normalization of neuronal network function in megalencephaly patient-derived iGluts (**Fig. 7j**).

## Discussion

In this study, we generated several new sets of patient-derived iPSC models carrying PROS- or megalencephaly-associated variants in *PIK3CA* (453del and E81K) and *AKT3* (T288I) and elucidated cellular and functional contributors to the etiology of this disorder during cortical development. We demonstrated that the pathogenic mutations (T288I, 453del, and E81K) promote telencephalic region-specific neural progenitor hyperproliferation involving dysregulated, *PI3K/AKT/mTOR* signaling, while also causing significant abnormalities in excitatory neuronal network activity, characterized by excessive neuron and neuronal network bursting and altered synaptic characteristics.

We additionally evaluated the effects of selective p110α inhibition on overgrowth and neuronal function, finding that chronic inhibition of p110α with alpelisib not only normalized mutation-associated progenitor hyperproliferation, but also effectively reversed the aberrant neuronal network activity and normalized levels of synaptic protein expression in induced glutamatergic neurons. By contrast, direct inhibition of *mTOR* with rapamycin produced only modest and inconsistent effects on neuronal phenotypes in T288I and 453del models. Similarly, A66 yielded limited improvements in neuronal network phenotypes, despite sharing the same p110α target as alpelisib and effectively normalizing progenitor hyperproliferation. Although A66 and alpelisib share a closely related chemical scaffold and both selectively inhibit p110α, structural differences between them may affect their stability under the chronic culture conditions used here. We emphasize that this remains a hypothesis: we did not measure target engagement at the endpoint of the multielectrode array experiments, and therefore cannot distinguish reduced pathway inhibition by A66 from a genuine difference in the functional consequences of p110α inhibition by the two compounds^32^. Therefore, together, our data identified that selective p110α inhibition with alpelisib may be a promising strategy for reversing neuronal dysfunction, extending the translational potential of a therapy that has already demonstrated clinical efficacy to treat neurological disease manifestations in these disorders.

Our data also bears on variant interpretation. AKT3 p.T288I is currently classified as a variant of uncertain significance, reflecting the absence of prior case reports and of functional data rather than evidence against pathogenicity. Available in silico evidence modelling predicts that the substitution disrupts AKT3 protein function but is uninformative as to the direction of that effect. The elevated AKT and RP-S6 phosphorylation, progenitor hyperproliferation, and the reversal of both by selective p110α inhibition reported here indicate that p.T288I produces a gain of pathway function in human neural cells.

Interestingly, our study demonstrated that, while all three mutations caused neural progenitor hyperproliferation, the cellular phenotypes exhibited variant-specific regional specificity, with *AKT3* T288I and *PIK3CA* 453del impacting dorsal telencephalic-like progenitors (forebrain), while *PIK3CA* E81K instead caused proliferation of ventral telencephalic MGE-like progenitors. We have observed similar regional or cell type-specific phenotypes in iPSC models of neurodevelopment carrying other pathogenic mutations; for example, *DNMT3A* mutations that cause the brain overgrowth and intellectual disability disorder Tatton-Brown-Rahman syndrome (TBRS)^19^ have distinct and much more pronounced effects on ventral neural progenitors than on dorsal telencephalic progenitors; subsequently, this resulted in greater disruption of GABAergic cortical interneuron than glutamatergic cortical excitatory neuron development and function. It will be important to assess whether these variants likewise affect other aspects of neuronal development and function in a regional or cell type specific manner in patients and to consider how this might influence treatment decisions as therapies developed in these and other *in vitro* models of human brain development advance to the clinic.

The regional or cell type-specific consequences of pathogenic mutation we observed here are also consistent with the observation that different activating *PIK3CA* variants (e.g. H1047R and E545K) produce distinct developmental outcomes in murine models, suggesting that both the mutation and neurodevelopmental context may influence pathogenic manifestation^15,33^. Our findings here suggest that *PIK3CA* variants may have lineage-specific or differential effects on progenitor proliferation during human neurogenesis, potentially influencing the extent or nature of brain overgrowth in affected individuals. This could relate to altered circuit function in these patients, although studies on murine models with related mutations have demonstrated that spontaneous seizures can occur in normocephalic mice lacking overt brain tissue dysplasia, indicating that abnormal neuronal network activity can develop independently of gross brain structural abnormalities ^33^.

In addition to progenitor hyperproliferation, we found that cortical excitatory neurons carrying each of these pathogenic mutations exhibited altered patterns of neuronal and network bursting, with elevated neuronal firing, more frequent bursting, and more frequent but shorter network bursts. It is not clear whether the mutation-associated progenitor hyperproliferation relates directly or indirectly to these later functional neuronal alterations. However, altered neuronal activity has also been reported in individuals with other pathogenic conditions, including tuberous sclerosis complex and focal cortical dysplasia, suggesting that the neuronal network alterations we observed here could also underlie pathogenesis in other neurodevelopmental disorders where *PI3K/AKT/mTOR* signaling is dysregulated^34–38^. Together, these data indicate that constitutive *PI3K/AKT/mTOR* signaling pathway activation affects not only cellular growth but also the temporal organization and coordination of neuronal network activity^14,39–42^.

As coordinated neuronal activity critically depends on the integrity of excitatory synapses ^43,44^, we also considered whether altered synaptic organization could potentially contribute to the network abnormalities observed in megalencephaly neurons. Interestingly, while several synaptic genes exhibited increased transcript expression in megalencephaly neuron samples, the abundance of key synaptic proteins, including PSD95 and AMPA receptors, was instead markedly reduced, and the density of synaptic puncta with co-localization of pre- and post-synaptic proteins was likewise diminished in megalencephaly neurons. A similar discordance between transcript and protein levels has been reported in other neurological disorders and highlights the complex relationship between transcriptional regulation and protein homeostasis^45,46^. A possible explanation for these discordant effects on the neuronal transcriptome versus proteome is that chronic *PI3K* pathway hyperactivation may uncouple transcriptional programs from protein synthesis and stability. As the *PI3K/AKT/mTOR* pathway is a central regulator of mRNA translation, protein synthesis, metabolism, and autophagy, prolonged pathway activation may impair translational efficiency, alter protein trafficking, or enhance protein degradation, thereby ultimately limiting the accumulation of mature synaptic proteins and formation of synaptic puncta, despite increased mRNA abundance^11,13,14,47,48^. Alternatively, elevated transcript levels may reflect a compensatory neuronal response aimed at maintaining synaptic function in the presence of reduced synaptic protein availability. The precise mechanisms responsible for this transcript versus protein discordance remain to be elucidated and represent an area for future investigation.

The reduction in protein levels of both PSD95 and AMPA receptors suggests that hyperactive *PI3K* signaling may disrupt the molecular organization of excitatory synapses. PSD95 serves as a critical postsynaptic scaffold required for stabilization and clustering of AMPA receptors, thereby regulating synaptic strength and network connectivity^49,50^. Consequently, disruption of PSD95 expression may compromise receptor localization and impair synaptic transmission, ultimately contributing to abnormal network activity^51^. Notably, alpelisib treatment reversed both reduction of PSD95 and AMPA receptor protein levels and synaptic puncta formation/density, in parallel with normalizing neuronal bursting patterns. Together, these findings indicate that restoration of synaptic architecture and density is closely associated with functional recovery in megalencephaly neurons. While these observations support a relationship between altered synaptic protein expression levels, synaptic density, and neuronal activity, further studies are needed to establish the underlying mechanism and determine whether changes in PSD95 and AMPA receptor expression levels are sufficient to normalize some aspects of network function.

A key finding of this study is that selective p110α inhibition with alpelisib can effectively rescue both megalencephaly-related cellular and functional abnormalities, whereas *mTOR* inhibition with Rapamycin produced only limited and inconsistent effects in T288I and 453del neurons. Alpelisib normalized hyperproliferation, normalized synaptic protein expression levels, and reversed related altered neuron and network hyperexcitability and bursting patterns, indicating that pathological signaling in megalencephaly extends beyond effects on *mTOR/AKT* and is also affected by perturbations to upstream *PI3K* activity. Consistent with this interpretation, pharmacological inhibition of *PI3K* signaling in conditional *PIK3CA* H1047R and E545K mouse models, which recapitulate key neurological features of PROS, rapidly suppressed seizure activity despite the persistence of structural abnormalities, including cortical dysplasia and megalencephaly. These findings indicate that *PIK3CA*-driven neuronal dysfunction remains dynamically regulated and amenable to therapeutic intervention during postnatal development^15^. Thus, key neurological manifestations associated with PROS are unlikely to arise solely from irreversible developmental abnormalities and instead reflect a chronic alteration of this signaling pathway that can be targeted pharmacologically.

In a cohort of 19 patients with severe PROS, treatment with alpelisib improved disease manifestations including tissue overgrowth, vascular malformations, and associated functional impairments^52^. Notably, in this series, imaging of one patient suggested improved cerebral perfusion after 180 days of alpelisib, and PET imaging showed reduced lesional hypermetabolism, however, neuronal and neurological outcomes were not assessed^52^. Similar observations have subsequently been described in individual PROS patients who failed to respond to sirolimus treatment but showed substantial reduction in fibroadipose overgrowth and improved clinical outcomes following molecular diagnosis of PROS and initiation of alpelisib therapy^53,54^. While these studies primarily focused on peripheral manifestations of PROS, the impact of p110α inhibition on neuronal function has remained largely unexplored. Our findings demonstrate that selective *PI3Kα* inhibition not only addresses the overgrowth-related manifestations of PROS reported in clinical studies^52,55^, but also rescues neuronal and synaptic dysfunction in patient-derived neuronal models, thereby expanding the potential therapeutic scope of alpelisib to neurological complications associated with PIK3CA-related disorders.

In summary, our study establishes patient-derived models of cortical development carrying pathogenic PROS and megalencephaly associated *PIK3CA* variants as a powerful platform for investigating disease mechanisms and therapeutic responses. Despite distinct effects of individual *PIK3CA* variants on neural development, all three megalencephaly models showed deficits in synaptic signaling and neuronal network function. Importantly, selective p110α inhibition with alpelisib robustly reversed these abnormalities, providing evidence that *PIK3CA*-driven neuronal dysfunction remains therapeutically reversible. Together, these findings extend the therapeutic relevance of *PI3Kα* inhibition beyond the established treatment of systemic PROS manifestations and support its potential application to the neurodevelopmental and functional consequences of the disorder.

### Limitations

While our findings demonstrate that pharmacological inhibition of PI3K p110α restores neuronal network activity and increases PSD95 and AMPA receptor expression in megalencephaly derived neurons, the precise mechanisms linking hyperactive *PI3K/AKT/mTOR* signaling to alterations in synaptic protein abundance remain unclear. mTOR signaling regulates multiple aspects of synaptic homeostasis, including protein synthesis, trafficking, degradation, and local dendritic translation. Therefore, it is difficult to determine whether the reduced PSD95 and AMPA receptor levels observed in megalencephaly neurons arise from impaired synthesis, altered receptor trafficking, enhanced protein turnover, or secondary adaptations to chronic network hyperexcitability. Furthermore, because neuronal activity and synapse composition are tightly interconnected, changes in network dynamics may themselves influence the expression and phosphorylation state of synaptic proteins. Future studies employing compartment-specific proteomics, ribosome profiling, and live-cell imaging approaches will be necessary to delineate how excessive *PI3K/AKT/mTOR* signaling remodels excitatory synapses to contribute to neuronal dysfunction in megalencephaly.

## Data availability

Source data underlying all quantified figure panels are provided in **Supplementary source data 1** (immunoblot, immunocytochemistry and synaptic puncta measurements) and **Supplementary source data 2** (HD-MEA neuronal and network activity measures). The six human iPSC lines generated in this study have been deposited at the WiCell Research Institute and are available under accession numbers WUSTLi002-A (AKT3-T288I), WUSTLi002-B (WT-A), WUSTLi003-A (PIK3CA-E453del), WUSTLi003-B (PDC), WUSTLi004-A (PIK3CA-E81K) and WUSTLi004-B (WT-P). Raw high-density multielectrode array recordings are too large for deposition as supplementary material and are available from the corresponding author on reasonable request. All other data supporting the findings of this study are available within the article and its Supplementary material.

## Acknowledgements

We thank the Genome Technology Access Center at the McDonnell Genome Institute (GTAC@MGI) at Washington University School of Medicine for help with genomics services. We also thank the Genome Engineering & Stem Cell Center (GESC@MGI) at Washington University in St. Louis for cell line engineering services. We thank Angela Sellitto for her assistance with human subject study coordination and clinical data collection. We gratefully acknowledge Christy Collins for her valuable consultation and for facilitating connections with the M-CM Network.

