## Supplementary Material for "Alpelisib normalizes altered signaling and neuronal network activity in human megalencephaly models"

### Table of Contents



**Supplementary Materials and methods** ... 3

- **Lentivirus production and stable line generation** ... 3
- **Reverse Transcription and Quantitative PCR (RT-qPCR)** ... 3
- **Immunocytochemistry** ... 4
- **Immunoblotting** ... 4
- **Dorsal telencephalic progenitor specification and cortical excitatory neuron differentiation** ... 5
- **Pharmacological treatment** ... 5
- **HD-MEA Preparation and Recording** ... 6

**Supplementary Figures** ... 7

- **Supplementary Fig. S1. Characterization of isogenic iPSC models with megalencephaly and PROS associated mutation.** ... 8
- **Supplementary Fig S2. T288I, 453DEL and E81K mutations have lineage-specific effects on outgrowth and proliferation of V-NPCs or D-NPCs.** ... 10
- **Supplementary Fig. S3. Development of neuronal and network activity in megalencephaly patient-derived iGluts from D35 to D45.** ... 11
- **Supplementary Fig. S4. HD-MEA highlights alterations in neuronal and network properties.** ... 12
- **Supplementary Fig. S5. Chronic treatment of D-NPCs or V-NPCs with A66 or alpelisib normalizes megalencephaly related overgrowth phenotype in T288I- and 453del D-NPCs and E81K V-NPCs.** ... 14
- **Supplementary Fig. S6. Chronic A66 or rapamycin treatment fails to consistently rescue neuronal network alteration relative to alpelisib.** ... 15

**Supplementary Tables** ... 16

- **Supplementary Table S1 Drug Dosing Range and $IC_{50}$ Values for *PIK3CA* inhibitors** ... 16
- **Supplementary Table S2 Clinvar description of PIK3CA/AKT3 variants** ... 17
- **Supplementary Table S3 Gene expression changes between megalencephaly patient iPSC-derived neurons/iGluts and their isogenic controls** ... 18
- **Supplementary Table S4 Definitions of extracted HD-MEA Matrices** ... 20
- **Supplementary Table S5 Antibodies used in this study** ... 21

**Supplementary Table S6 qPCR primers used in this study** .......... 22

**References for Supplementary Material** .......... 23

### Supplementary Materials and methods

#### Lentivirus production and stable line generation

Lentivirus was produced in Lenti-X-293T cells (Takara Bio), by transfecting the cells with envelope (pMD2.G), packaging (psPAX2), and transfer plasmid (pLVX-UbC-rtTA-Ngn2:2A: EGFP) at a ratio of 2:3:5 using Trans-IT Lenti transfection reagent (Mirus). pMD2.G and psPAX2 were gifts from Didier Trono (Addgene plasmids #12259 and #12260, respectively), pLVX-UbC-rtTA-Ngn2:2A: EGFP was a gift from Fred Gage (Addgene plasmid # 127288). Lenti-X-293T cells were grown in HEK media containing DMEM, high glucose, and no glutamine (Gibco), and supplemented with 10% FBS (Gibco), Glutamax, β-Mercaptoethanol, Non-Essential Amino Acids and Penicillin-Streptomycin Solution, Sodium Pyruvate (Life Technologies) and HEPES buffer (Life Technologies). Lentivirus was concentrated using Lenti-X-Concentrator (Takara Bio) per the manufacturer's instructions, re-suspended in Opti-MEM media (Gibco), and stored at -80°C.

Transduction of human pluripotent stem cell models was aided by the addition of 5 μg/mL polybrene (Sigma-Aldrich) immediately before the addition of lentivirus. Cells were allowed to recover for 48 hours before applying puromycin selection (500 ng/mL). Once cells were selected, they were maintained under selection until D 6 of iGlut differentiation.

#### Reverse Transcription and Quantitative PCR (RT-qPCR)

RNA was isolated using the NucleoSpin RNA kit (Macherey-Nagel) or TRIzol Reagent (Invitrogen) and quantified using a NanoDrop ND-1000 spectrophotometer (Thermo Scientific). cDNA was made using ≥1 μg of RNA, with the High-Capacity cDNA Reverse Transcription Kit (Applied Biosystems). Equal quantities of cDNA were used as template for quantitative PCR (qPCR) using the Applied Biosystem StepOne Plus or Quantstudio 3 quantitative PCR system. Gene expression was normalized to GAPDH]as the endogenous control and calculated using the 2^–ΔΔCt method relative to isogenic control (or DMSO vehicle control for drug-treatment experiments)and all primers used are detailed in Supplementary Table 6. Data was generated from a minimum of 3 biological replicates, each with 3 technical replicates. All statistics were performed using relative abundance and data is presented as fold change over the appropriate control.

### Immunocytochemistry

For immunocytochemistry of D-NPCs or V-NPCs, Cells were passaged using Accutase onto Matrigel and laminin coated plasticware and were maintained in the corresponding media N2B27- for D-NPCs or VSM supplemented with SB-431542, LDN-193189, SAG and XAV-939 for V-NPCs. Medias were supplemented with Y-27632 for the passage and then cells were fed with corresponding media. For ICC cells were fixed in 4% Paraformaldehyde (Sigma-Aldrich) and blocked for non-specific binding using 5% donkey serum (Sigma-Aldrich) with 0.1% Triton X-100 (Sigma-Aldrich) in PBS for 1 hour at room temperature. Primary antibodies (Supplementary Table 5) were added overnight at 4°C before cells were washed with PBS 3X and incubated with secondary antibodies for 1 hour at room temperature. Cells were counterstained with DAPI (Sigma-Aldrich) for 3 minutes. After washing with PBS cells were mounted with ProLong™ Glass Antifade Mountant (Invitrogen™). Images were obtained using an epifluorescence microscope and processed with ImageJ. Quantification was performed using a minimum of 3 random images taken from at least 3 independent biological replicates using CellProfiler [1], requiring a minimum of 60% overlap between immunofluorescence signal and DAPI counterstaining for co-localization to be acknowledged. For puncta staining, quantification was performed using Intellicount and ImageJ, requiring pre- and post-synaptic puncta to be localized to MAP2 staining with data represented as puncta density normalized to total MAP2 area within each image [2,3].

### Immunoblotting

Protein was isolated in RIPA buffer (Abcam) supplemented with Halt™ Protease and Phosphatase Inhibitor Cocktail (Thermo Scientific™) and imunoblotted using Bolt™ 4 to 12%, Bis-Tris, 1.5 mm, Mini Protein Gels (Invitrogen™). Proteins were transferred to 0.2 µm nitrocellulose membranes (Bio-Rad) and nonspecific antibody binding was blocked by incubation for 1 hour in a 5% milk solution. Blots were incubated with primary antibodies (Supplementary Table 5) overnight at 4°C and secondary HRP conjugated antibodies (Invitrogen), were applied at a 1:5,000 dilution for 1 hour at room temperature, after blots were washed. Visualization was performed by chemiluminescence using SuperSignal™ West Pico PLUS Chemiluminescent Substrate (Thermo Scientific™), all band intensities were normalized to GAPDH loading controls, and a minimum of 3 biological replicates were used for statistical analysis. Statistical analysis was performed on normalized signal intensity, data is presented as fold change compared to appropriate controls, and complete blots are presented in supplementary figures.

#### Dorsal telencephalic progenitor specification and cortical excitatory neuron differentiation

To specify iPSCs as dorsally patterned neural progenitors, EBs were generated and transferred into dorsal telencephalic neuroectoderm specification medium (DSM) supplemented with 10 µM SB-431542, 100 nM LDN-193189, 10 µM Y-27632 and 2 µM XAV-939; this was designated day 0 (D0) of differentiation. DSM was composed of two-thirds DMEM/F12 (Gibco) and one-third Neurobasal™ Medium (Gibco), supplemented with N2 (Life Technologies), B-27 without vitamin A, GlutaMAX, β-mercaptoethanol, non-essential amino acids and penicillin-streptomycin. On D2 and D4, EBs were fed with DSM containing 10 µM SB-431542, 100 nM LDN-193189 and 2 µM XAV-939, and from D6 to D10 with DSM containing 10 µM SB-431542 and 100 nM LDN-193189. On D10, EBs were plated onto Matrigel- and laminin (5 µg/mL)-coated plates and maintained in unsupplemented DSM until D20, when cells were harvested as dorsally patterned neural progenitors (D-NPCs).

For terminal differentiation, D-NPCs were plated onto poly-D-lysine- and laminin-coated cultureware and cultured in dorsal telencephalic neuroectoderm differentiation medium (DDM), consisting of two-thirds DMEM/F12 (Gibco) and one-third Neurobasal™ Medium (Gibco) supplemented with N2 (Life Technologies), B-27, GlutaMAX, β-mercaptoethanol and penicillin-streptomycin. DDM was supplemented with CultureOne™ from D24 to D27, and with 5 µM DAPT and 1 µM PD0332991 (PD) from D28 to D32. Cells were subsequently maintained in DDM containing 20 ng/mL BDNF, 200 µM ascorbic acid and 0.5 µM cytarabine until D40, at which point they were considered immature glutamatergic neurons (D-INs).

#### Pharmacological treatment

For NPC experiments, D-NPCs and V-NPCs were treated continuously with A66 (2 µM) or alpelisib (2.5 µM) from D6 of neural specification until collection. For HD-MEA experiments, iGluts were treated with A66 (2 µM), alpelisib (2.5 µM), rapamycin (10 nM) or vehicle control DMSO, from D15 to D45, with compounds replenished at each medium change.

### HD-MEA Preparation and Recording

MEAs were cleaned and prepared by sequentially washing electrode with ethanol and DPBS before sterilization was performed by 15-minute exposure to UV. MEAs were simultaneously coated with poly-ornithine and polyethylenimine overnight at 37℃ before they were washed with water and dried at room temperature in a sterile environment. D6 iGlut differentiations and rat primary cortical astrocytes (Gibco™) were dissociated and combined in a 70:30 ratio of iGlut:astrocytes and this suspension supplemented with 40 μg/ml laminin was plated directly onto each MEA (using 25 μL per MEA) and then MEAs were incubated for 1.5 hours at 37℃ before fresh N2B27 media was added to each MEA. MEA cultures were maintained in N2B27 medium and transitioned to maturation medium on D 16, with media changes performed every 3-4 Ds thereafter. Neuronal activity was recorded on D 35, 40 and 45 from 1024- or 2304-electrodes sampled simultaneously from each MEA at a rate of 10 kHz/channel with raw data high pass filtered at 100 Hz. The recording chamber was maintained between 36.5 and 38℃ and 5% CO2 for the duration of each 10-minute recording. Action potentials (spikes) were defined using a precise timing spike detection algorithm as activity with greater amplitude than 8x standard deviation on each channel. An electrode burst was defined using an inter-spike-interval (ISI) algorithm, as a period with a minimum of 10 spikes separated by a maximum ISI of 70 ms and a bursting electrode was defined as an electrode with >2 bursts in a 10-minute recording. Finally neuronal network bursting was defined using a recruitment-based algorithm with a minimum threshold of 0.1 spikes/s across a minimum of 20% of active electrodes, using a 100 ms bin size, and requiring a 250-spike minimum. All active electrodes (spiking rate > 0.1 Hz) were included in the analysis of neuronal and neuronal network activity unless otherwise stated. For each condition, three MEAs were plated and the same MEAs were recorded longitudinally on days 35, 40 and 45. The MEA, rather than the individual electrode, was treated as the unit of analysis for HD-MEA measures except spikes per network burst and network burst duration, which were analyzed on network-burst events pooled from the three HD-MEA measures except inter-network burst interval (INBI), network burst duration and spikes per network burst, which were analyzed on network-burst events pooled from the three MEAs per condition. MEAs with fewer than 2% active electrodes were excluded from analysis.

### Supplementary Figures

Figure S1

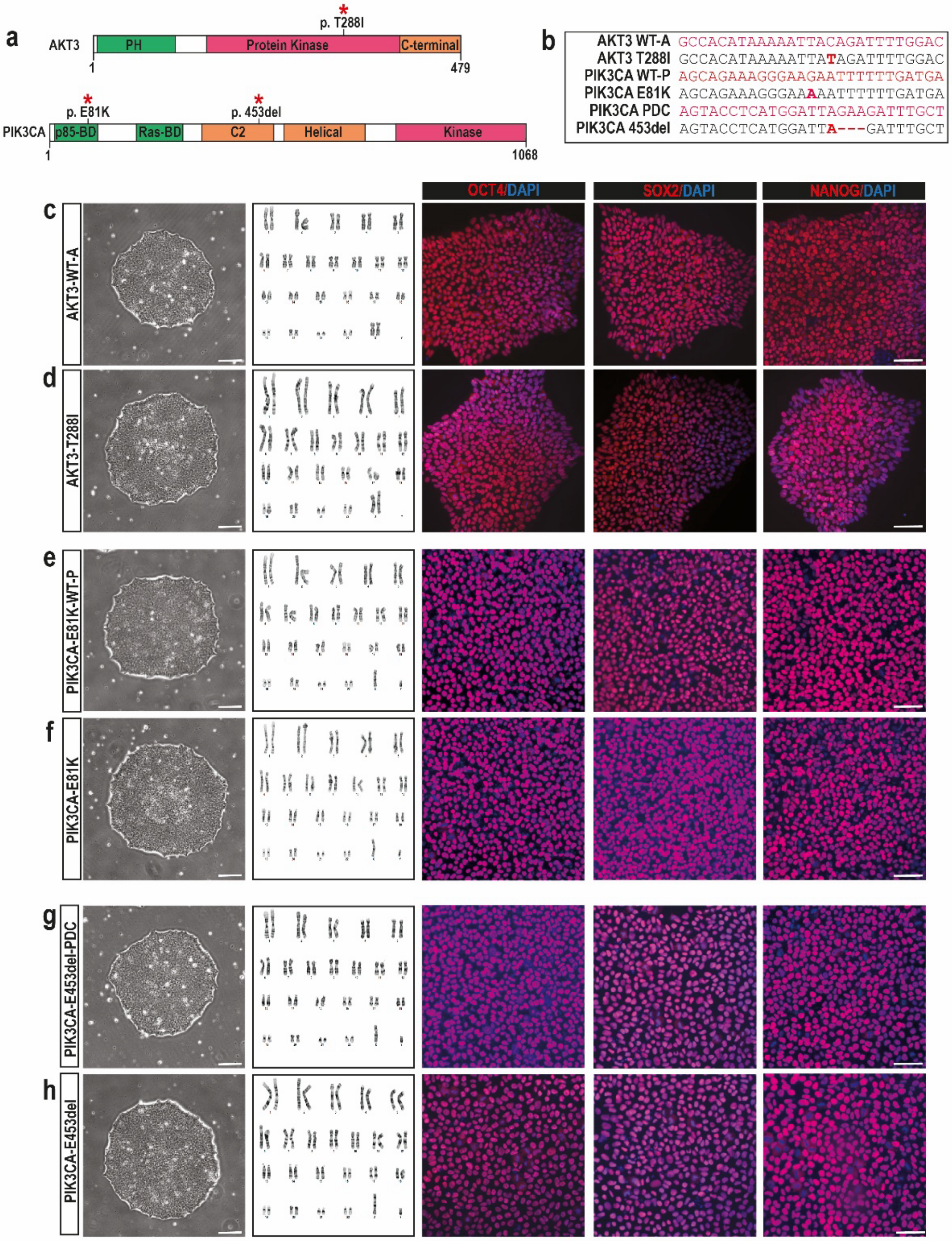

### Supplementary Fig. S1. Characterization of isogenic iPSC models with megalencephaly and PROS associated mutation.

**(a)** Schematic of *AKT3* and *PIK3CA* proteins, representing annotated domains and location of the mutations in kinase domain of *AKT3* and p85 binding and C2 domains of *PIK3CA*. (**b)** Sequence variants present in *AKT3* and *PIK3CA* cDNA in T288I, E81K and 453del iPSCs models alongside their isogenic controls is shown in red. (**c-h)** Representative bright field images, G-banded karyotyping analysis and immunostaining for the pluripotency markers *OCT4, SOX2 and NANOG* (with DAPI counterstaining) of iPSCs from PROS and megalencephaly patients expressing the (**d**) *AKT3* p.T288I, (**f**) *PIK3CA* (p.E81K) , or (**h**) PIK3CA (p.453del) mutations. (**c-e**) iPSC models carrying each mutation were derived from fibroblast cultures of patients with somatic mosaicism for *AKT3* p.T288I (**c**) or *PIK3CA* p.E81K (**e**), while (**d-f**) iPSC models derived from the same patients but lacking the mutation served as isogenic controls. (**g**) Models carrying the *PIK3CA* p.E453del mutation were derived from a patient with a heterozygous germline mutation, and a matched isogenic control model (PDC; **h**) was generated by correcting the mutation using CRISPR/Cas9 base editing. Scale bar=50 μm for bright field images and fluorescent images.

### Figure S2

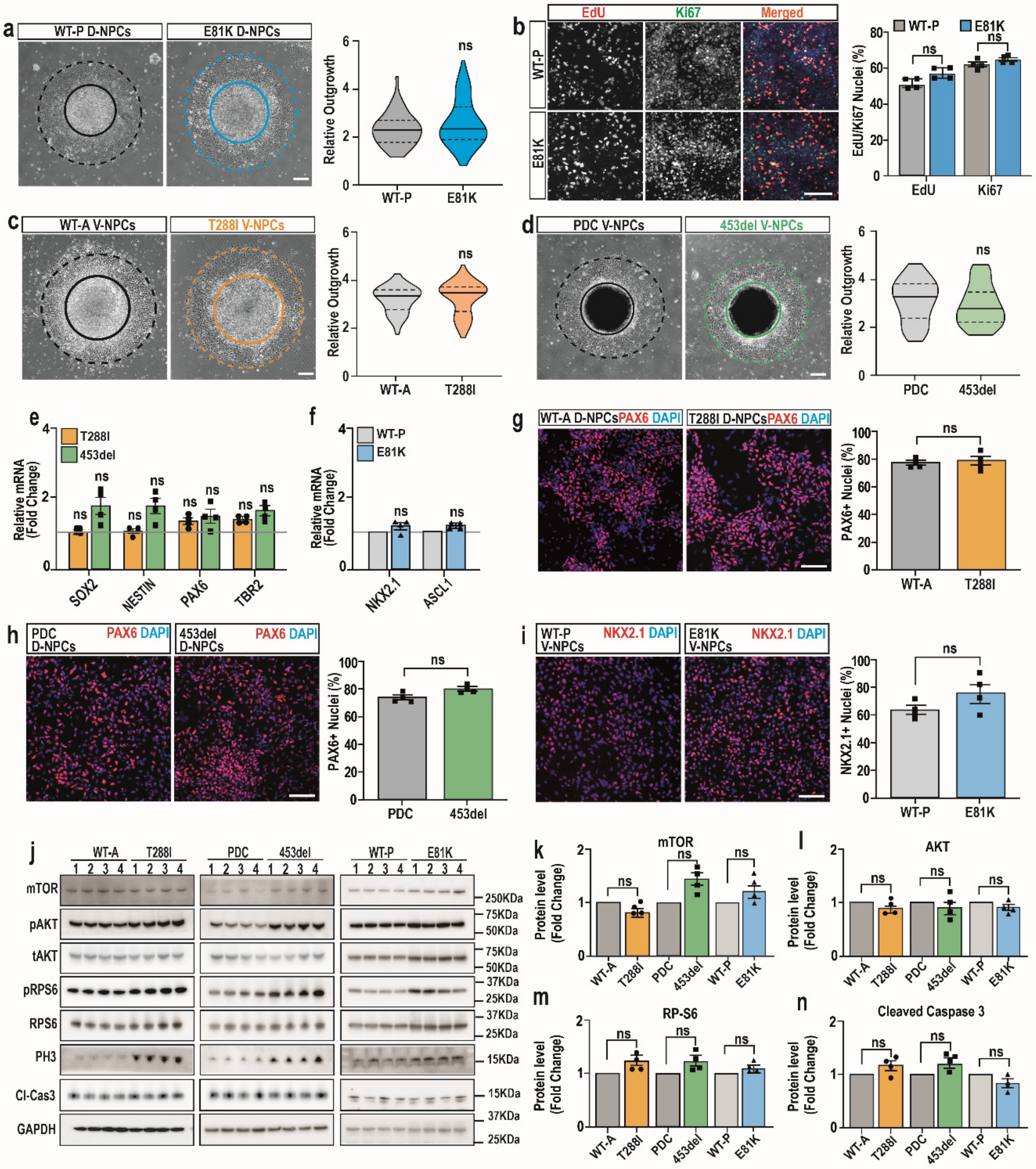

a
WT-P D-NPCs
E81K D-NPCs
Relative Outgrowth
6
4
2
0
ns
WT-P
E81K
b
EdU
Ki67
Merged
WT-P
E81K
EdU/Ki67 Nuclei (%)
80
60
40
20
0
WT-P
E81K
ns
ns
EdU
Ki67
c
WT-A V-NPCs
T288I V-NPCs
Relative Outgrowth
6
4
2
0
ns
WT-A
T288I
d
PDC V-NPCs
453del V-NPCs
Relative Outgrowth
6
4
2
0
ns
PDC
453del
e
Relative mRNA (Fold Change)
4
2
0
T288I
453del
ns ns ns ns ns ns ns ns
SOX2
NESTIN
PAX6
TBR2
f
Relative mRNA (Fold Change)
4
2
0
WT-P
E81K
ns ns
NKX2.1
ASCL1
g
WT-A D-NPCs PAX6 DAPI
T288I D-NPCs PAX6 DAPI
PAX6+ Nuclei (%)
100
80
60
40
20
0
ns
WT-A
T288I
h
PDC D-NPCs PAX6 DAPI
453del D-NPCs PAX6 DAPI
PAX6+ Nuclei (%)
100
80
60
40
20
0
ns
PDC
453del
i
WT-P V-NPCs NKX2.1 DAPI
E81K V-NPCs NKX2.1 DAPI
NKX2.1+ Nuclei (%)
100
80
60
40
20
0
ns
WT-P
E81K
j
WT-A T288I
1 2 3 4 1 2 3 4
PDC 453del
1 2 3 4 1 2 3 4
WT-P E81K
1 2 3 4 1 2 3 4
mTOR
250KDa
pAKT
75KDa
50KDa
tAKT
75KDa
50KDa
pRPS6
37KDa
25KDa
RPS6
37KDa
25KDa
PH3
15KDa
Cl-Cas3
15KDa
GAPDH
37KDa
25KDa
k
mTOR
Protein level (Fold Change)
2
1
0
ns ns ns
WT-A
T288I
PDC
453del
WT-P
E81K
l
AKT
Protein level (Fold Change)
2
1
0
ns ns ns
WT-A
T288I
PDC
453del
WT-P
E81K
m
RP-S6
Protein level (Fold Change)
2
1
0
ns ns ns
WT-A
T288I
PDC
453del
WT-P
E81K
n
Cleaved Caspase 3
Protein level (Fold Change)
2
1
0
ns ns ns
WT-A
T288I
PDC
453del
WT-P
E81K

### Supplementary Fig S2. T288I, 453DEL and E81K mutations have lineage-specific effects on outgrowth and proliferation of V-NPCs or D-NPCs.

**(a-b)** Representative images of plated (**a**) E81K D-NPC sphere, showing size (solid lines) and extent of outgrowth (dotted lines), with relative outgrowth quantified and normalized to sphere size at D12, (**b**) Representative images and quantification of the EdU and Ki67 immunopositive fraction of E81K D-NPCs. (**c-d)** Representative images and quantification of (**c**) T288I and (**d**) 453DEL V-NPC sphere size (solid lines) and extent of outgrowth (dotted lines), with relative outgrowth quantified and normalized to sphere size at D12. (**e-f)** Quantification of changes in mRNA expression level for the (**e**) pan- and dorsal neural progenitor and (**f**) ventral neural progenitor markers in T288I and 453DEL D-NPCs and E81K V-NPCs respectively. (**g-i)** Representative images and quantification of PAX6 immunopositive fraction of (**g**) T288I and (**h**) 453del D-NPCs and (**i**) NKX2.1 immunopositive fraction of E81K V-NPCs. (**j)** Representative immunoblotting images for proteins and (**k-n)** quantification of the relative abundance of *mTOR*, *Pan-AKT*, *ribosomal protein S6*, and *cleaved Caspase 3* in T288I and 453del D-NPCs and E81K V-NPCs, versus their isogenic controls. Data is represented as mean +/- SEM with individual biological replicates indicated (**b,e,f,g,h,i,k,l,m,n**) or as distributions with median (bold line) and upper and lower quartiles (dotted lines) indicated (**a,c,d**) and was analyzed by Students T-Test, versus isogenic controls (**a-n**). n=4 biological replicate experiments for all conditions, ns=not significant . Scale bars=100 µm (**a,c,d**,), 50 µm (**g,h,i**).

Figure S3

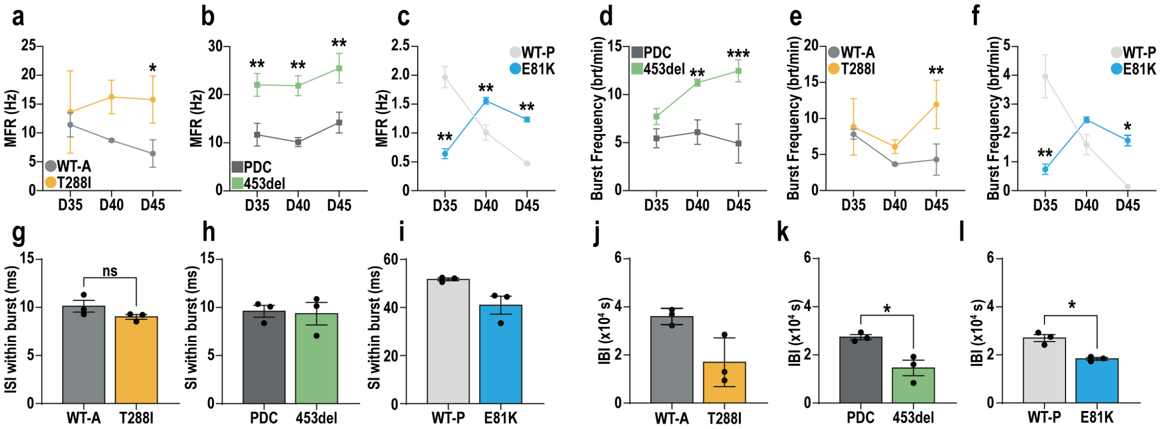


#### Supplementary Fig. S3. Development of neuronal and network activity in megalencephaly patient-derived iGluts from D35 to D45.

((**a-c**) Inter-spike interval (ISI) within bursts, (**d-f**) inter-burst interval (IBI), (**g-i**) network burst (NB) frequency in (**g**) 453del, (**h**) T288I and (**i**) E81K iGluts, and (**j-l**) inter-network burst interval (INBI) in (**j**) T288I, (**k**) 453del and (**l**) E81K iGluts compared to their isogenic controls (WT-A, PDC and WT-P) at D35, D40 and D45. Data in (**a-i**) are represented as mean +/- SEM of n=3 MEAs from independent differentiations, recorded at each time point, and were analyzed by repeated-measures two-way ANOVA with Šídák's multiple comparisons test between genotypes at each time point. INBI (**j-l**) is represented as mean +/- SEM of individual network-burst intervals pooled from three MEAs per condition. pValues: *$p<0.05$; **$p<0.01$; ***$p<0.001$; ****$p<0.0001$.

Figure S4

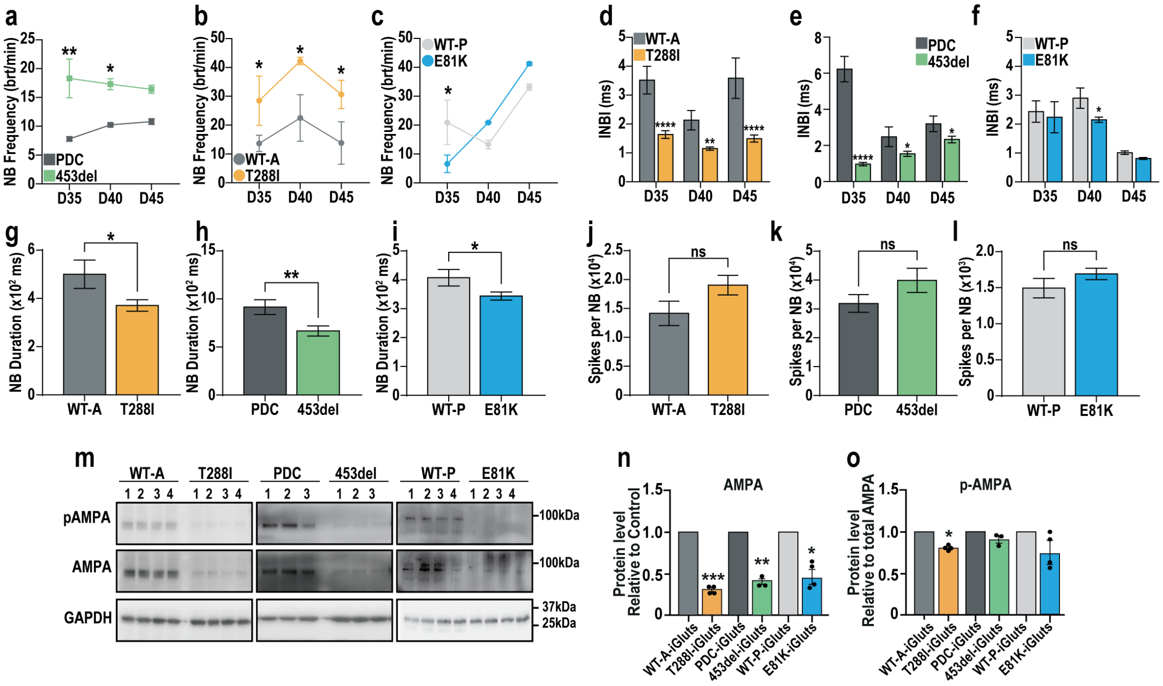


#### Supplementary Fig. S4. HD-MEA highlights alterations in neuronal and network properties.

(**a-c**) Mean firing rate (MFR) in (**a**) T288I, (**b**) 453del and (**c**) E81K iGluts, (**d-f**) electrode bursting frequency in (**d**) 453del, (**e**) T288I and (**f**) E81K iGluts, (**g-i**) network burst (NB) duration and (**j-l**) spikes per network burst in (**a, d, g, j**) T288I, (**b, e, h, k**) 453del and (**c, f, i, l**) E81K iGluts compared to their isogenic controls at D45. (**m**) Representatives immunoblot images and (**n-o**) quantification of (**n**) total AMPA receptor levels normalized to GAPDH and (**o**) phosphorylated AMPA receptor (S845) levels normalized to total AMPA receptor in T288I, 453del and E81K iGluts relative to their isogenic controls. Data in (**a-f**) are represented as mean +/- SEM with individual MEAs from n=3 independent differentiations indicated and were analyzed by two-tailed Welch's t-test; NB duration and spikes per network burst (**g-l**) are represented as mean +/- SEM of individual network-burst events pooled from three MEAs per condition and were analyzed by two-tailed Welch's t-test. Immunoblotting data (**n-o**) are represented as mean +/- SEM with individual biological replicates indicated and were analyzed by Students T-Test versus isogenic controls; n=3-4 biological replicate experiments. pValues: $*p<0.05$; $**p<0.01$; $***p<0.001$, ns=not significant.

### Figure S5

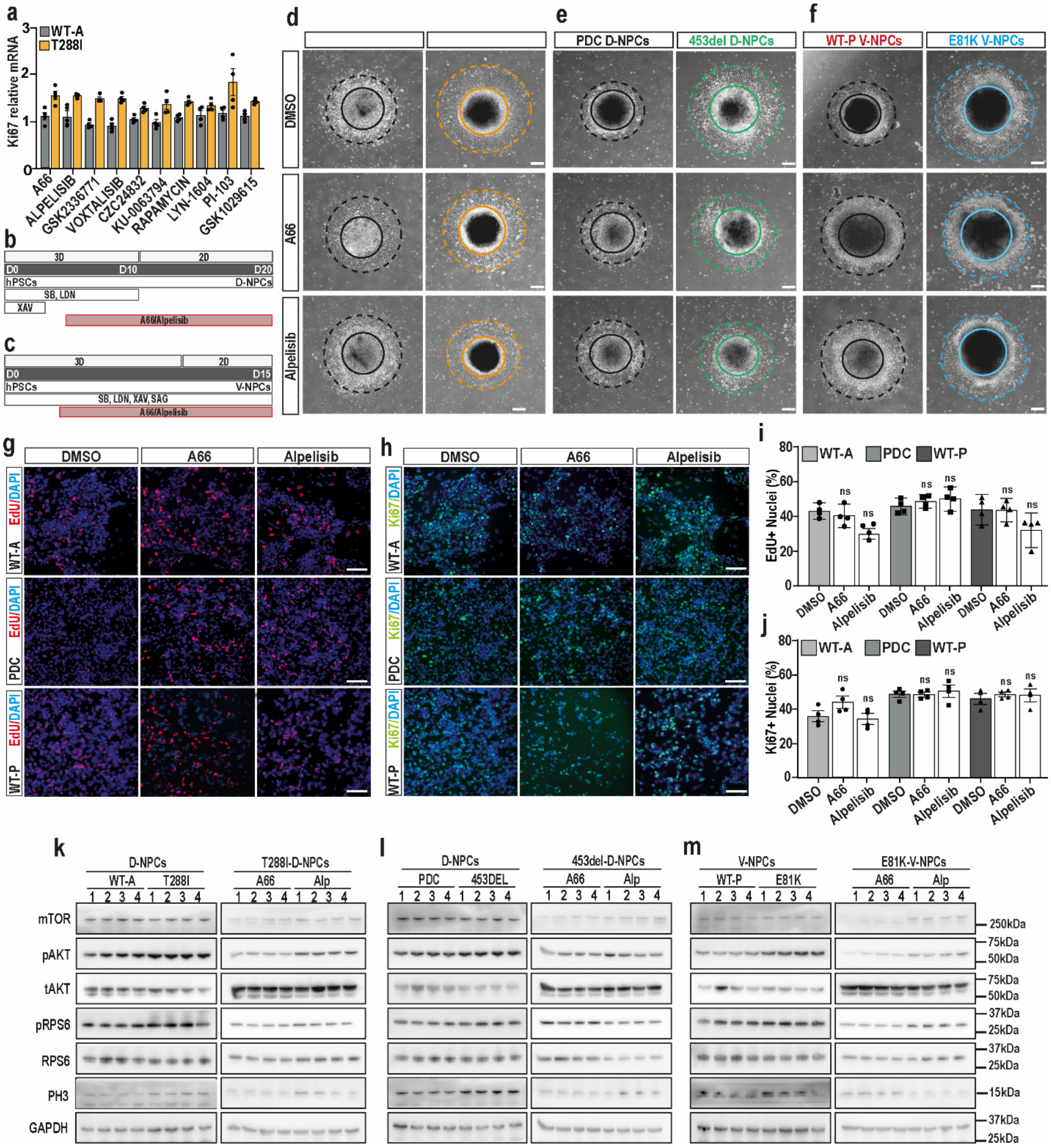

a
Ki67 relative mRNA
3
2
1
0
WT-A
T288I
A66
ALPELISIB
GSK2336771
VOXTALISIB
CZC24832
KU-0063794
RAPAMYCIN
LYN-1604
PI-103
GSK1029615
b
3D
2D
D0
D10
D20
hPSCs
D-NPCs
SB, LDN
XAV
A66/Alpelisib
c
3D
2D
D0
D15
hPSCs
V-NPCs
SB, LDN, XAV, SAG
A66/Alpelisib
d
DMSO
A66
Alpelisib
e
PDC D-NPCs
453del D-NPCs
f
WT-P V-NPCs
E81K V-NPCs
g
DMSO
A66
Alpelisib
WT-A EdU/DAPI
PDC EdU/DAPI
WT-P EdU/DAPI
h
DMSO
A66
Alpelisib
WT-A Ki67/DAPI
PDC Ki67/DAPI
WT-P Ki67/DAPI
i
EdU+ Nuclei (%)
80
60
40
20
0
WT-A
PDC
WT-P
ns ns ns ns ns ns
DMSO A66 Alpelisib DMSO A66 Alpelisib DMSO A66 Alpelisib
j
Ki67+ Nuclei (%)
80
60
40
20
0
WT-A
PDC
WT-P
ns ns ns ns ns ns
DMSO A66 Alpelisib DMSO A66 Alpelisib DMSO A66 Alpelisib
k
D-NPCs
WT-A T288I
1 2 3 4 1 2 3 4
T288I-D-NPCs
A66 Alp
1 2 3 4 1 2 3 4
mTOR
pAKT
tAKT
pRPS6
RPS6
PH3
GAPDH
l
D-NPCs
PDC 453DEL
1 2 3 4 1 2 3 4
453del-D-NPCs
A66 Alp
1 2 3 4 1 2 3 4
m
V-NPCs
WT-P E81K
1 2 3 4 1 2 3 4
E81K-V-NPCs
A66 Alp
1 2 3 4 1 2 3 4
250kDa
75kDa
50kDa
75kDa
50kDa
37kDa
25kDa
37kDa
25kDa
15kDa
37kDa
25kDa

### Supplementary Fig. S5. Chronic treatment of D-NPCs or V-NPCs with A66 or alpelisib normalizes megalencephaly related overgrowth phenotype in T288I- and 453del D-NPCs and E81K V-NPCs.

**(a)** Targeted screen of *PI3K/mTOR* inhibitors at low dose (Supplementary Table 1) in T288I versus isogenic control (WT-A) D-NPCs. (**b-c)** Neural progenitor cells (NPCs) with dorsal (**b**, D-NPC) or ventral (**c**, V-NPC) telencephalic character were specified from iPSCs by D 20 and D15, respectively, with chronic treatment of A66 or alpelisib. (**d-f)** Representative images of plated (**d**) T288I and (**e**) 453del D-NPC and (**f**) E81K V-NPCs sphere size (solid lines) and extent of outgrowth (dotted lines), with relative outgrowth quantified and normalized to sphere size at D12 in the vehicle (DMSO) control and with chronic drug treatment with A66 (second panel) or alpelisib (third panel). (**g-j)** Representative images of (**g**) EDU and (**h**) Ki67 immunopositive WT-A (upper panel) and PDC D-NPCs (middle panel) and WT-P V-NPCs (lower panel) with (**i,j**). quantification of the immunopositive cell fraction. (**k-m**) Representative immunoblot images of *mTOR*, Pan-*AKT*, phosphor-*AKT* (S473), ribosomal protein S6, phospho-ribosomal protein S6 (S240/244) and phospho-Histone 3 protein levels in (**k**) T288I and (**l**) 453del D-NPCs and (**m**) E81K V-NPCs, with (right panels) and without (left panels) drug treatment. Data quantification (in main Figure 5) is represented as mean +/- SEM with individual biological replicates indicated (**i,j**) and was analyzed by Students T-Test, versus isogenic controls. n=3-4 biological replicate experiments for all conditions, pValues: $*p<0.05$; $**p<0.01$; $***p<0.001$. Scale bars=100 µm (**d,e,f**), 50 µm (**g,h**).

Figure S6

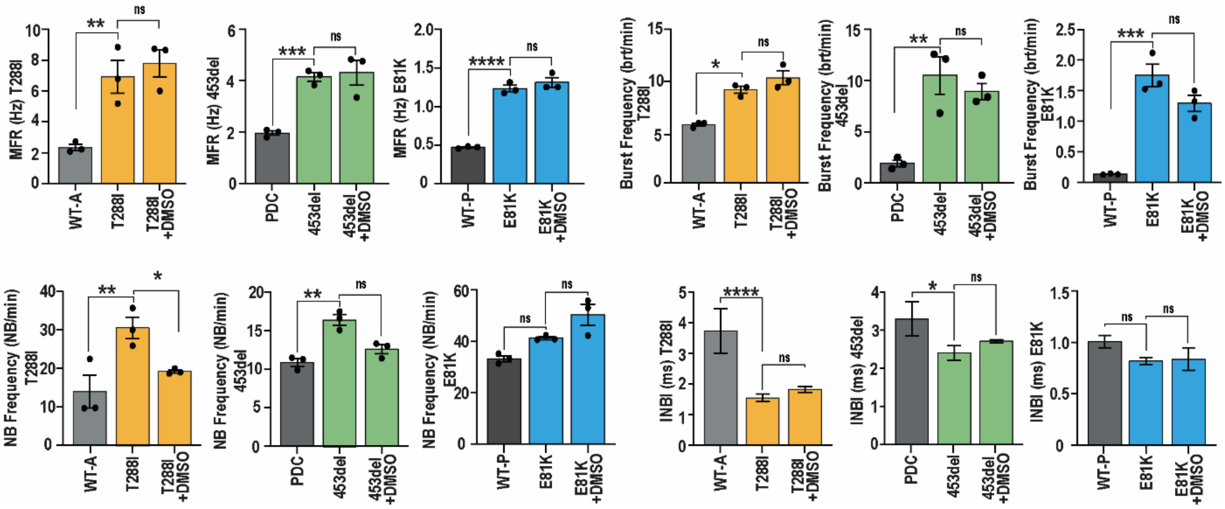


#### Supplementary Fig. S6. Vehicle (DMSO) treatment has minimal effects on neuronal and network activity in megalencephaly patient-derived iGluts

Quantification of (**a-c**) mean firing rate (MFR), (**d-f**) electrode bursting frequency, (**g-i**) network burst (NB) frequency and (**j-l**) inter-network burst interval (INBI) in isogenic control, untreated mutant and DMSO-treated mutant iGluts for the (**a, d, g, j**) T288I, (**b, e, h, k**) 453del and (**c, f, i, l**) E81K models at D45. Data in (**a-i**) are represented as mean +/- SEM with individual MEAs from n=3 independent differentiations indicated; INBI (**j-l**) is represented as mean +/- SEM of individual network-burst intervals pooled from three MEAs per condition. pValues: $*p<0.05$; $**p<0.01$; $***p<0.001$; $****p<0.0001$, ns=not significant.

### Supplementary Tables

**Supplementary Table S1 Drug Dosing Range and $IC_{50}$ Values for *PIK3CA* inhibitors**

| Inhibitors/drugs | Target | Low Doses (μM) | High Doses (μM) | IC50 (μM) |
| --- | --- | --- | --- | --- |
| Alpelisib | *PI3Ka* | 0.5 | 5 | 0.005 |
| A66 | *PI3Ka* | 0.5 | 5 | 0.032 |
| PI-103 | *PI3α, PI3Kβ, PI3Kδ, PI3Kγ, mTOR* | 0.5 | 5 | 0.002 |
| GSK1059615 | *PI3Kα, PI3Kβ, PI3Kδ, PI3Kγ, mTOR* | 0.5 | 5 | 0.002 |
| KU-0063794 | *mTOR* | 0.02 | 0.2 | 0.01 |
| Rapamycin | *mTOR* | 0.00001 | 0.0001 | 0.0001 |
| GSK2636771 | *PI3Kβ* | 0.5 | 5 | 0.0052 |
| Voxtalisib | *PI3Kγ, pan PI3K inhibitor* | 0.5 | 5 | 0.009 |
| CZC24832 | *PI3Kγ* | 0.5 | 5 | 0.027 |
| LYN-1604 | *ULK1 (Autophagy-Related Protein)* | 0.5 | 5 | 1.6 |

**Supplementary Table S2 Clinvar description of PIK3CA/AKT3 variants**

| | ***Mutations*** | |
|---|---|---|
| ***AKT3 (p.T288I)*** | ***PIK3CA (p.E453del)*** | ***PIK3CA (p.E81K)*** |
| This sequence change replaces threonine, which is neutral and polar, with isoleucine, which is neutral and non-polar, at codon 288 of the AKT3 protein (p.Thr288Ile). This variant is not present in population databases (gnomAD no frequency). This variant has not been reported in the literature in individuals affected with AKT3-related conditions. Invitae Evidence Modeling of protein sequence and biophysical properties (such as structural, functional, and spatial information, amino acid conservation, physicochemical variation, residue mobility, and thermodynamic stability) indicates that this missense variant is expected to disrupt AKT3 protein function with a positive predictive value of 95%. In summary, the available evidence is currently insufficient to determine the role of this variant in disease. Therefore, it has been classified as a Variant of Uncertain Significance. | The PIK3CA c.1359_1361del; p.Glu453del variant (rs587776933) is reported in the literature in several individuals affected with megalencephaly-capillary malformation (MCAP) or megalencephaly-polymicrogyria-polydactyly-hydrocephalus (MPPH) syndromes and was found to occur de novo in at least two (Mirzaa 2016, Riviere 2012). This variant is absent from general population databases (Exome Variant Server, Genome Aggregation Database), indicating it is not a common polymorphism. This variant deletes a single glutamate residue leaving the rest of the protein in-frame. Functional studies suggest cells expressing the variant protein have increased phosphatidylinositol-3,4,5-triphosphate levels, suggestive of elevated PI3K-AKT-mTOR signaling (Riviere 2012). Additionally, another variant at this codon (c.1357G>A; p.Glu453Lys) has been reported in individuals with MCAP or other overgrowth syndromes and is considered disease-causing (Mirzaa 2016). Based on available information, the p.Glu453del variant is considered to be pathogenic. References: Mirzaa G et al. PIK3CA-associated developmental disorders exhibit distinct classes of mutations with variable expression and tissue distribution. JCI Insight. 2016 Jun 16;1(9):e87623. PMID: 27631024. Riviere JB et al. De novo germline and postzygotic mutations in AKT3, PIK3R2 and PIK3CA cause a spectrum of related megalencephaly syndromes. Nat Genet. 2012 Jun 24;44(8):934-40. PMID: 22729224. | This variant has previously been reported in multiple unrelated individuals with PIK3CA-related segmental overgrowth syndrome (PMID: 31585106, PMID: 22729224, PMID: 25915946). PIK3CA variants associated with PROS, including this patient's alteration, overlap those reported as oncogenic variants found in multiple tumor types (cBioPortal and NCI's Genomic Data Commons cancer databases). The p.Glu81Lys replaces the glycine at codon 81 with lysine within the PI3K adaptor-binding domain of the protein (UniProt P42336). Experimental studies have demonstrated that the p.Glu81Lys variant causes overactivation of the PI3K/AKT/mTOR pathway (PMID: 25915946). |

**Supplementary Table S3 Gene expression changes between megalencephaly patient iPSC-derived neurons/iGluts and their isogenic controls**

| ***Target genes*** | ***RNA abundance (mean ± SEM)*** | | ***Change*** | ***RNA abundance (mean ± SEM)*** | | ***Change*** |
|---|---|---|---|---|---|---|
| | ***WT-A*** | ***T288I*** | | ***WT-A-iGluts*** | ***T288I-iGluts*** | |
| ***Pan Neuronal markers*** | | | | | | |
| *MAP2* | 0.042±0.0007 | 0.098±0.0070** | ↑ | 0.017±0.0046 | 0.030±0.0053 | |
| *NEUN* | 0.075±0.0013 | 0.111±0.0080 | | 0.526±0.0481 | 0.857±0.1607 | |
| *TBR1* | 0.506±0.0094 | 1.046±0.0754* | ↑ | 0.025±0.0076 | 0.057±0.0068* | ↑ |
| *TUBBIII* | 1.891±0.0351 | 4.933±0.3556** | ↑ | 15.76±0.8133 | 26.26±1.6388** | ↑ |
| ***Synaptic Markers*** | | | | | | |
| *PSD95* | 1.405±0.0275 | 3.643±0.3191** | ↑ | 4.468±0.1632 | 7.548±1.1246** | ↑ |
| *SYP* | 0.099±0.0041 | 0.360±0.0422** | ↑ | 0.526±0.0182 | 0.782±0.1470 | |
| *SYN1* | 0.182±0.0078 | 0.852±0.0873*** | ↑ | 0.690±0.0455 | 1.260±0.1851** | ↑ |
| ***Glutamate signaling*** | | | | | | |
| *GRIN2A* | 0.004±0.0001 | 0.019±0.0044** | ↑ | 0.107±0.0031 | 0.217±0.0188** | ↑ |
| *GRIN2B* | 0.067±0.0038 | 0.463±0.0349** | ↑ | 0.081±0.0050 | 0.108±0.0045* | ↑ |
| *GRIN1* | 0.144±0.0044 | 0.523±0.0489*** | ↑ | 1.148±0.0506 | 1.698±0.1475* | ↑ |
| *GRIA1* | 0.179±0.0056 | 0.839±0.0743*** | ↑ | 0.276±0.0053 | 0.433±0.0083*** | ↑ |
| *VGLUT1* | 0.079±0.0026 | 0.402±0.0360** | ↑ | 0.344±0.0246 | 0.629±0.0489** | ↑ |
| VGLUT2 | 0.241±0.0119 | 1.355±0.1592* | ↑ | 2.035±0.1108 | 3.385±0.1554*** | ↑ |
| ***Ion channels*** | | | | | | |
| *SCN9A* | 0.090±0.0061 | 0.455±0.0477*** | ↑ | 1.944±0.1323 | 2.232±0.6034 | |
| *KCNQ3* | 0.054±0.0019 | 0.282±0.0249** | ↑ | 0.289±0.0212 | 0.730±0.0462*** | ↑ |
| *KCNN3* | 0.217±0.0028 | 0.202±0.0194 | | 0.125±0.0047 | 0.241±0.0229** | ↑ |
| *KCNB2* | 0.122±0.0060 | 0.444±0.0414** | ↑ | 0.636±0.0328 | 1.167±0.2186 | |

*$p < 0.05$; **$p < 0.01$; ***$p < 0.001$ (unpaired t test)

| ***Target genes*** | ***RNA abundance (mean ± SEM)*** | | ***Change*** | ***RNA abundance (mean ± SEM)*** | | ***Change*** |
|---|---|---|---|---|---|---|
| | ***PDC*** | ***453*** | | ***PDC-iGluts*** | ***453-iGluts*** | |
| ***Pan Neuronal markers*** | | | | | | |
| *MAP2* | 0.011±0.0008 | 0.014±0.0003* | ↑ | 0.028±0.0050 | 0.129±0.0125*** | ↑ |
| *NEUN* | 0.725±0.1242 | 1.255±0.1215* | ↑ | 0.053±0.0054 | 0.360±0.0576** | ↑ |
| *TBR1* | 0.019±0.0016 | 0.036±0.0007*** | ↑ | 0.131±0.0339 | 1.092±0.0927*** | ↑ |
| *TUBBIII* | 34.63±1.7726 | 41.71±3.7746 | | 4.295±0.3870 | 11.55±3.5203 | |
| ***Synaptic Markers*** | | | | | | |
| *PSD95* | 6.993±0.9621 | 10.77±0.6625** | ↑ | 1.112±0.0706 | 3.483±0.7788* | ↑ |
| *SYP* | 1.668±0.1528 | 2.633±0.1958* | ↑ | 0.115±0.0133 | 0.677±0.1005** | ↑ |
| *SYN1* | 1.527±0.0379 | 1.818±0.0757* | ↑ | 0.083±0.0044 | 0.369±0.0972* | ↑ |
| ***Glutamate signaling*** | | | | | | |
| *GRIN2A* | 0.114±0.0077 | 0.165±0.0134* | ↑ | 0.021±0.0049 | 0.120±0.0200** | ↑ |
| *GRIN2B* | 0.224±0.0112 | 0.303±0.0167* | ↑ | 0.045±0.0062 | 0.415±0.0406** | ↑ |
| *GRIN1* | 1.076±0.0423 | 1.843±0.1854* | ↑ | 0.113±0.0089 | 0.540±0.0974** | ↑ |
| *GRIA1* | 0.906±0.0347 | 1.233±0.0792* | ↑ | 0.458±0.0469 | 1.303±0.1841** | ↑ |
| *VGLUT1* | 0.940±0.0475 | 0.924±0.0339 | | 0.015±0.0011 | 0.059±0.0088** | ↑ |
| VGLUT2 | 4.143±0.1694 | 4.896±0.2547 | | 0.382±0.0136 | 1.539±0.2662** | ↑ |
| ***Ion channels*** | | | | | | |
| *SCN9A* | 2.095±0.0721 | 2.089±0.1537 | | 0.208±0.0156 | 0.720±0.1977 | |
| *KCNQ3* | 0.142±0.0073 | 0.231±0.0291* | ↑ | 0.038±0.0060 | 0.055±0.0035 | |
| *KCNN3* | 1.197±0.0787 | 1.893±0.1739* | ↑ | 0.114±0.0237 | 0.360±0.0655* | ↑ |
| *KCNB2* | 0.163±0.0336 | 0.621±0.0816*** | ↑ | 0.075±0.0121 | 0.137±0.0338 | |

*$p < 0.05$; **$p < 0.01$; ***$p < 0.001$ (unpaired t test)

| ***Target genes*** | ***RNA abundance (mean ± SEM)*** | | ***Change*** | ***RNA abundance (mean ± SEM)*** | | ***Change*** |
|---|---|---|---|---|---|---|
| | ***WT-P*** | ***E81K*** | | ***WT-P-iGluts*** | ***E81K-iGluts*** | |
| ***Pan Neuronal markers*** | | | | | | |
| *MAP2* | 0.001±0.0003 | 0.004±0.0010* | ↑ | 0.014±0.0017 | 0.267±0.0250 | ↑ |
| *NEUN* | 0.014±0.0030 | 0.056±0.0112* | ↑ | 0.028±0.0060 | 0.139±0.0186** | ↑ |
| *TBR1* | 0.245±0.1083 | 0.398±0.1275 | ↑ | 0.486±0.0214 | 0.909±0.2101 | ↑ |
| *TUBBIII* | 3.020±0.8489 | 6.485±0.7437* | ↑ | 6.750±0.1623 | 10.71±2.3365* | ↑ |
| ***Synaptic Markers*** | | | | | | |
| *PSD95* | 0.395±0.0969 | 1.025±0.2121 | ↑ | 0.784±0.0192 | 2.125±0.3168** | ↑ |
| *SYP* | 0.005±0.0014 | 0.061±0.0097** | ↑ | 0.104±0.0028 | 0.342±0.010** | ↑ |
| *SYN1* | 0.021±0.0047 | 0.034±0.0076 | ↑ | 0.172±0.0028 | 0.245±0.0102* | ↑ |
| ***Glutamate signaling*** | | | | | | |
| *GRIN2A* | 0.002±0.0001 | 0.027±0.0038*** | ↑ | 0.023±0.0002 | 0.0716±0.0132** | ↑ |
| *GRIN2B* | 0.021±0.0090 | 0.003±0.0003 | ↓ | 0.043±0.0017 | 0.098±0.0014* | ↑ |
| *GRIN1* | 0.001±0.0007 | 0.006±0.0012** | ↑ | 0.113±0.0001 | 0.215±0.0023* | ↑ |
| *GRIA1* | 0.272±0.1115 | 0.057±0.0076 | ↓ | 0.539±0.0220 | 0.123±0.0121* | ↓ |
| *VGLUT1* | 0.003±0.0004 | 0.108±0.0212** | ↑ | 0.0775±0.008 | 0.261±0.0281*** | ↑ |
| VGLUT2 | 0.003±0.0011 | 0.127±0.0345 | ↑ | 0.0735±0.014 | 0.290±0.0512** | ↑ |
| ***Ion channels*** | | | | | | |
| *SCN9A* | 0.034±0.0072 | 0.046±0.0091 | | 0.0672±0.0142 | 0.111±0.012* | ↑ |
| *KCNQ3* | 0.034±0.0007 | 0.012±0.0018*** | ↓ | 0.0683±0.0014 | 0.0313±0.005** | ↓ |
| *KCNN3* | 0.013±0.0023 | 0.097±0.0105** | ↑ | 0.119±0.03272 | 0.612±0.0491** | ↑ |
| *KCNB2* | 0.014±0.0008 | 0.071±0.0113* | ↑ | 0.0281±0.0161 | 0.175±0.0173** | ↑ |

*$p < 0.05$; **$p < 0.01$; ***$p < 0.001$ (unpaired t test)

**Supplementary Table S4 Definitions of extracted HD-MEA Matrices**

| ***Matrics*** | ***Abbreviation*** | ***Unit*** | ***Explanation*** |
| --- | --- | --- | --- |
| Mean Firing Rate | MFR | Spikes/s | MFR is a measure of all spikes detected from each electrode and divided by the duration of the considered time interval |
| Burst Frequency | BF | Bursts/min | BF is a measure of total number of single-unit bursts divided by the duration of the considered time interval |
| Mean Burst Duration | MBD | Millisecond (ms) | MBD measures the average duration of single unit bursts over the considered time interval computed as the time difference between the last spike and the first spikes in the bursts. |
| Spikes per burst | SPB | | SPB represents the average number of spikes in a single-unit burst. |
| Inter-spike-interval within Burst | ISI within Burst | Millisecond (ms) | ISI within Burst represents the mean ISI for spikes within a burst, averaged across the spikes of each burst taken for all units. |
| Inter burst interval | IBI | Second (s) | IBI is the interval between two consecutive bursts. |
| IBI Coefficient of variation | IBI CoV | | IBI CoV Computes the coefficient of variation (standard deviation/mean) of the spikes IBI over the considered time |
| ISI Inter-quartile-range within Burst | ISI IQR within Burst | Millisecond (ms) | This metric provides a measure of single unit burst ISI regularity. |
| Network burst Frequency | NBF | Network burst/min | NBF represents the number of Network Bursts across the well, over the considered time interval, divided the duration of the interval (in minutes) |
| Network Burst duration | NBD | Second (s) | NBD represents the duration of network burst. |
| Inter network burst interval | INBI | Second (s) | INBI is the interval between two consecutive Network bursts. |
| Spikes per network burst | SPNB | | SPNB represents the number of spikes falling in each network burst across the well, over the considered time interval. |
| Network Burst peak | NBP | Hertz (Hz) | This matric compute the maximum activity rate (peak measured as spikes pe second) in Network bursts, averaged by the number of units participating in that network burst, for each spike network burst across the well, over the considered time interval. |
| ISI within Network burst | ISI within network burst | Millisecond (ms) | ISI within NB represents the mean ISI within each spike network bursts across the well, over the considered time interval. |
| IQR of ISI within Network Bursts | | Millisecond (ms) | This matric compute the ISI, Inter-quartile-range value for each spike network burst across the overall considered time interval and provides a measure of network burst ISI regularity. |

**Supplementary Table S5 Antibodies used in this study**

| Target | Species | Supplier | Catalog Number |
| --- | --- | --- | --- |
| AKT | Rabbit | Cell Signaling | 4691S |
| p-AKT | Rabbit | Cell Signaling | 9275S |
| Phospho AMPA | Rabbit | Cell signaling | 13185T |
| AMPA Receptor | Rabbit | Cell signaling | 8084T |
| Cleaved Caspase 3 | Rabbit | Abcam | AB32042 |
| GAPDH | Mouse | Cell Signaling | 97166 |
| Histone H3 (phospho S10) | Rabbit | Cell Signaling | 53348S |
| KI67 | Rabbit | Abcam | ab15580 |
| mTOR | Rabbit | Cell Signaling | 2983S |
| p-mTOR | Rabbit | Cell Signaling | 5536S |
| NANOG | Rabbit | Cell Signaling | 4903T |
| NKX2.1 | Rabbit | Cell Signaling | 12373S |
| Pax6 | Rabbit | Abcam | AB5790 |
| POU5F1/Oct4 | Rabbit | Cell Signaling | 2840T |
| PSD95 Antibody | Mouse | Cederlane | 124011(SY) |
| RPS6 | Rabbit | Cell Signaling | 2217S |
| p-RPS6 | Rabbit | Cell Signaling | 5364S |
| SOX2 | Rabbit | Cell Signaling | 3579T |
| SYN1 Antibody | Mouse | Cederlane | 106008(SY) |
| Anti Rabbit IgG | Goat | Cell Signaling | 35401S |
| Anti Mouse Alexa Flour 488 | Donkey | Invitrogen | A21202 |
| Anti Rabbit Alexa Fluor Plus 555 | Donkey | Invitrogen | A32794 |
| Anti Guinea Pig Alex Flour 555 | Goat | Invitrogen | A21435 |
| Anti Mouse Alexa Flour Plus 405 | Donkey | Invitrogen | A48257 |
| Anti Rabbit Alexa Fluor Plus 488 | Donkey | Invitrogen | A32790 |

**Supplementary Table S6 qPCR primers used in this study**

| qPCR primer target | Forward (5’-3’) | Reverse (5’-3’) |
| --- | --- | --- |
| ASCL1 | TCTCATCCTACTCGTCGGACGA | CTGCTTCCAAAGTCCATTCGCAC |
| GAPDH | CTGGTAAAGTGGATATTGTTGCCAT | TGGAATCATATTGGAACATGTAAACC |
| GRIA1 | CGAGCTTTCCCGTTGATACAT | TCTGCCACTTGTAATGGTCAATG |
| GRIN1 | CCAGTCAAGAAGGTGATCTGCAC | TTCATGGTCCGTGCCAGCTTGA |
| GRIN2A | TGGACGTGAACGTGGTAGC | CCCCCATGAATGCCCAAGAT |
| GRIN2B | TTCCGTAATGCTCAACATCATGG | TGCTGCGGATCTTGTTTACAAA |
| KCNB2 | GGAGAAACCTAACTCATCAGTGG | CCAAATTCGTCCGTTTCCTGCAG |
| KCNN3 | GCCTTATCAGTCTGTCCACCATC | TACAGGATGCGCTCGTAGGTCA |
| KCNQ3 | CGTCTGATTGCCGCCACCTTTT | TTCTGACGGTGTTGCTCCTGCA |
| KI67 | TCCTTTGGTGGGCACCTAAGACCTG | TGATGGTTGAGGTCGTTCCTTGATG |
| MAP2 | CTCAGCACCGCTAACAGAGG | CATTGGCGCTTCGGACAAG |
| MCM2 | ATGATCGAGAGCATCGAGAACC | GCCAAGTCCTCATAGTTCACCA |
| NESTIN | TCAAGATGTCCCTCAGCCTGGA | AAGCTGAGGGAAGTCTTGGAGC |
| NEUN | TACGCAGCCTACAGATACGCTC | TGGTTCCAATGCTGTAGGTCGC |
| NKX2.1 | AGCACACGACTCCGTTCTC | GCCCACTTTCTTGTAGCTTTCC |
| PAX6 | TGGGCAGGTATTACGAGACTG | ACTCCCGCTTATACTGGGCTA |
| PSD95 | TCCACTCTGACAGTGAGACCGA | CGTCACTGTCTCGTAGCTCAGA |
| SCN9A | CCTCAGAGCTTTGTCCATTTCA | TTGTCTGCATAGTAGGGGTCC |
| SOX2 | GCTACAGCATGATGCAGGACCA | TCTGCGAGCTGGTCATGGAGTT |
| SYN1 | CAAACTGCGGTAGTCTCCGTT | GCCAGAGTTACATAGACAAGGTC |
| SYP | TGGTGTTCGGCTTCCTGAA | GCGGCCCAGCCTGTCT |
| TBR1 | GCAGCAGCTACCCACATTCA | AGGTTGTCAGTGGTCGACGATA |
| TBR2 | AAATGGGTGACCTGTGGCAAAGC | CTCCTGTCTCATCCAGTGGGAA |
| TUBBIII | GGCCAAGGGTCACTACACG | GCAGTCGCAGTTTTCACACTC |
| VGLUT1 | CTGGGGCTACATTGTCACTCA | GCAAAGCCGAAAACTCTGTTG |
| VGLUT2 | GGGAGACAATCGAGCTGACG | TGCAGCGGATACCGAAGGA |
